# A comparative analysis of the mitochondrial genome of *Dictyostelium giganteum*

**DOI:** 10.64898/2026.12.14.773875

**Authors:** Kishan Kurpati, Aditya Sharma, Kumari Khushi, Jayarama S. Kadandale, Bibha Choudhary, Vidyanand Nanjundiah

**Affiliations:** Centre for Human Genetics, Electronic City (Phase I), Bengaluru 560100, India; Institute of Bioinformatics and Applied Biotechnology, Electronic City (Phase I), Bengaluru 560100, India

**Keywords:** dictyostelid, social amoeba, heteroplasmy, gene segment order, NUMTs, mitonuclear discordance

## Abstract

We present annotated mitochondrial genome sequences of seven naturally occurring strains of *Dictyostelium giganteum* from one forest, compare them with one another, with the nuclear genomes of the same strains, and with the mitochondrial genomes of other dictyostelids. The mitochondrial genome is a single circle of 50,333 or 50,334 base pairs with all its genes on one strand, and exists as two variants, MtvarI and MtvarII, in the seven strains. Five carry only one variant, and the other two carry both. The variants differ at 15 positions, comprising 13 base substitutions, a seven-base inversion and an extra A between genes. MtvarII makes up about 44% of the mitochondrial DNA in one of these two strains and about 78% in the other. Publicly available RNA sequencing data from another strain of the species reveal a third variant, MtvarIII, which differs from both MtvarI and MtvarII. All mitochondrial genomes of *D. giganteum* show the same conserved A–C–B segmental order of conserved blocks of genes seen in other *Dictyostelium* species. Among the seven strains of *D. giganteum*, mitochondrial DNA varies much less than nuclear DNA. *D. giganteum* does not contain nuclear copies of mitochondrial DNA (NUMTs), unlike several other dictyostelid genomes including its closest relatives. Phylogenies of dictyostelid species deduced from nuclear and from mitochondrial protein sequences differ at three branch points.

## Introduction

*Dictyostelium giganteum* Singh (Singh 1947) is a social amoeba found in soil and animal dung (Raper 1984; Sathe et al. 2010). As with other dictyostelids, when starved, amoebae aggregate via chemotaxis and form a fruiting body. The process involves cell differentiation and reproductive division of labour, with some amoebae becoming dormant spores that rise to the top of a stalk formed by the rest, which die (Whittingham and Raper 1960; Raper 1984). In nature, aggregates can be made up of amoebae of a single species, but are typically multi-clonal, and the reproductive cells in a fruiting body are comprised of several genotypes (Sathe et al. 2010, 2014). Cells belonging to different genotypes can differ in fitness-related traits (Kaushik et al. 2006; Sathe and Nanjundiah 2018). The last feature motivated us to undertake a comparative study of the genomes of co-existing and co-aggregating *D. giganteum*. Besides, since strains of the same species act as the raw material for natural selection, it is of basic interest to obtain a feeling for the extent of genetic variation among them. Further, the following three points are relevant for the present study. (a) Mitochondrial genes influence both the growth-to-development transition and cell type specification in the closely related species *D. discoideum* (e.g. Inazu et al. 1999; Chida et al. 2004); (b) differences in mitochondrial DNA can lead to natural selection at the organismal level (e.g. Kilpatrick and Rand 1995; James and Ballard 2003); and (c) in the yeast *Saccharomyces cerevisiae*, selection between mitochondrial variants within a cell influences the efficiency of mitochondrial transmission across cell generations (Taylor et al. 2002).

The best studied dictyostelid, *D. discoideum*, is reported to contain a mitochondrial genome made up of 55,564 bp of DNA. As in other known dictyostelid mitochondrial genomes, all genes lie on the same strand, and the universal genetic code is followed (Ogawa et al. 2000). Gene order in the mitochondrial genome is also largely conserved across dictyostelid species (Heidel and Glöckner 2008; Prommarit et al. 2025), but whether gene order and segment order are the same in all strains of a species is unknown. Prommarit et al. (2025) divided dictyostelid mitochondrial genomes into three segments, A, B and C, within each of which gene order is conserved. Segment order is the order of the three around the circle.

Pieces of mitochondrial DNA are often copied into the nuclear genome, where they are called NUMTs (Lopez et al. 1994). Their amount differs widely between genomes, and a NUMT can be mistaken for a mitochondrial variant (Bensasson et al. 2001; Hazkani-Covo et al. 2010). Inferred phylogenetic relationships often differ depending on whether they are based on mitochondrial or nuclear DNA sequences (Toews and Brelsford 2012). The reasons can include hybridisation, incomplete lineage sorting, selection or the different inheritance of the two genomes (Ballard and Whitlock 2004). In the dictyostelids too, trees from mitochondrial proteins differ from rRNA trees at deep branches (Prommarit et al. 2025). Mitochondria are usually inherited from one parent (Birky 2001), as in the dictyostelid *Heterostelium pallidum* (studied as *Polysphondylium pallidum*; Mirfakhrai et al. 1990), but *D. discoideum* progeny can take them from a third cell and carry two or more mitochondrial variants within the same progeny amoeba (Bloomfield et al. 2019). Comparing whole mitochondrial and nuclear genomes of several strains of one species would show whether the two genomes vary to the same extent.

In an earlier publication (Sharma et al. 2026) we presented a consensus genome of *D. giganteum*, built from the assemblies of six strains with that of strain 46a3 as the backbone. Its mitochondrial sequence (CM184272.1) is the mitochondrial contig of the 46a3 assembly; it was reported as 50,452 bp, with 36 protein-coding genes and tRNA genes for 14 amino acids, nearly all open reading frames lying on the same strand. Here, we confirm, slightly modify, and extend the earlier findings by assembling separate mitochondrial genome sequences of the six strains, now supplemented by the addition of a seventh, 46d2. By including mitochondrial genomes of strains of dictyostelid species that have not been compared so far, we analyse inter-strain and inter-species differences in mitochondrial DNA and comment on their implications for phylogeny and social interactions. We ask: What does the mitochondrial genome of *D. giganteum* contain? Do strains carry more than one variant? Do the mitochondrial and nuclear genomes vary to the same extent among strains? How does the mitochondrial genome compare with those of other dictyostelids in segment order, NUMTs and the evolutionary relationships it implies? Publicly available RNAseq data on a *D. giganteum* strain were analysed for ancillary information (NCBI BioProject PRJNA48443, record BCM-HGSC 2010). The strain is presumed to originate from the USA or Northern Europe.

## Materials and methods

The *D. giganteum* strains are the same six that were used to arrive at a consensus genome (Sharma et al. 2026), and are supplemented now with a seventh, 46d2. With modifications made when required, published protocols were used for assembling their mt genomes as well as for analysing other DNA sequences including those from the RNAseq strain, assembling them, and comparing nuclear and mt DNA. In all, we used 36 dictyostelid mitochondrial genomes from 25 species: 31 taken from genome assemblies of 20 species, among them those of our seven *D. giganteum* strains, and 5 published in GenBank as complete mitochondrial genomes, each of a different species (Online Resource 1, Supplementary Methods 4). Of the 25 species, 21 are represented by one genome each and four by several strains: *D. giganteum* (7), *D. discoideum* (3), *D. citrinum* (3) and *D.* cf. *discoideum* (2), together 36 genomes. Details are provided in the Supplementary Methods of Online Resource 1. Assembly settings, genomic and RNA sequencing read filters, and software versions are listed in Online Resource 1, Supplementary Methods 9. The seven mitochondrial genome sequences are deposited in GenBank and the analysis scripts on Zenodo (see Data availability and Code availability).

Claude Opus 5.5 (Anthropic) was used only to proofread the text, to help design the scripts that draw the figures and to check the syntax of the other scripts. The authors take full responsibility for the content of this article.

## Results

### Broad features of the D. giganteum mitochondrial genome

The seven *D. giganteum* strains studied by us carry two mitochondrial genome variants, which we refer to as MtvarI and MtvarII; publicly available RNAseq data from another strain point to a third, MtvarIII (described below). MtvarI is the sole variant in five strains (46a3, F4, F5, F15, F16) and is a single circular genome of 50,333 bp. The remaining two strains, 46c6 and 46d2, carry, besides MtvarI, a second circular genome of 50,334 bp, MtvarII (Table 1; Online Resource 2, Table 2). MtvarI contains 34 protein-coding genes, 3 rRNA genes (*rnl*, *rns* and a 5S rRNA gene) and 17 tRNA genes, together with 10 further open reading frames (stretches of at least 200 nt that begin with ATG and end at a stop codon, not contained in any of the 34 genes), all on one strand (Fig. 1; Online Resource 1, Table S1); two of the open reading frames, *rps3.2* and *rps11.2*, resemble parts of ribosomal protein genes. MtvarI and MtvarII have the same genes and open reading frames. MtvarI is identical to the sequence reported earlier for 46a3 (CM184272.1; Sharma et al. 2026), except that CM184272.1 repeats 119 bp at its two ends and is annotated differently (Online Resource 1, Supplementary Note 2).

**Fig. 1.**
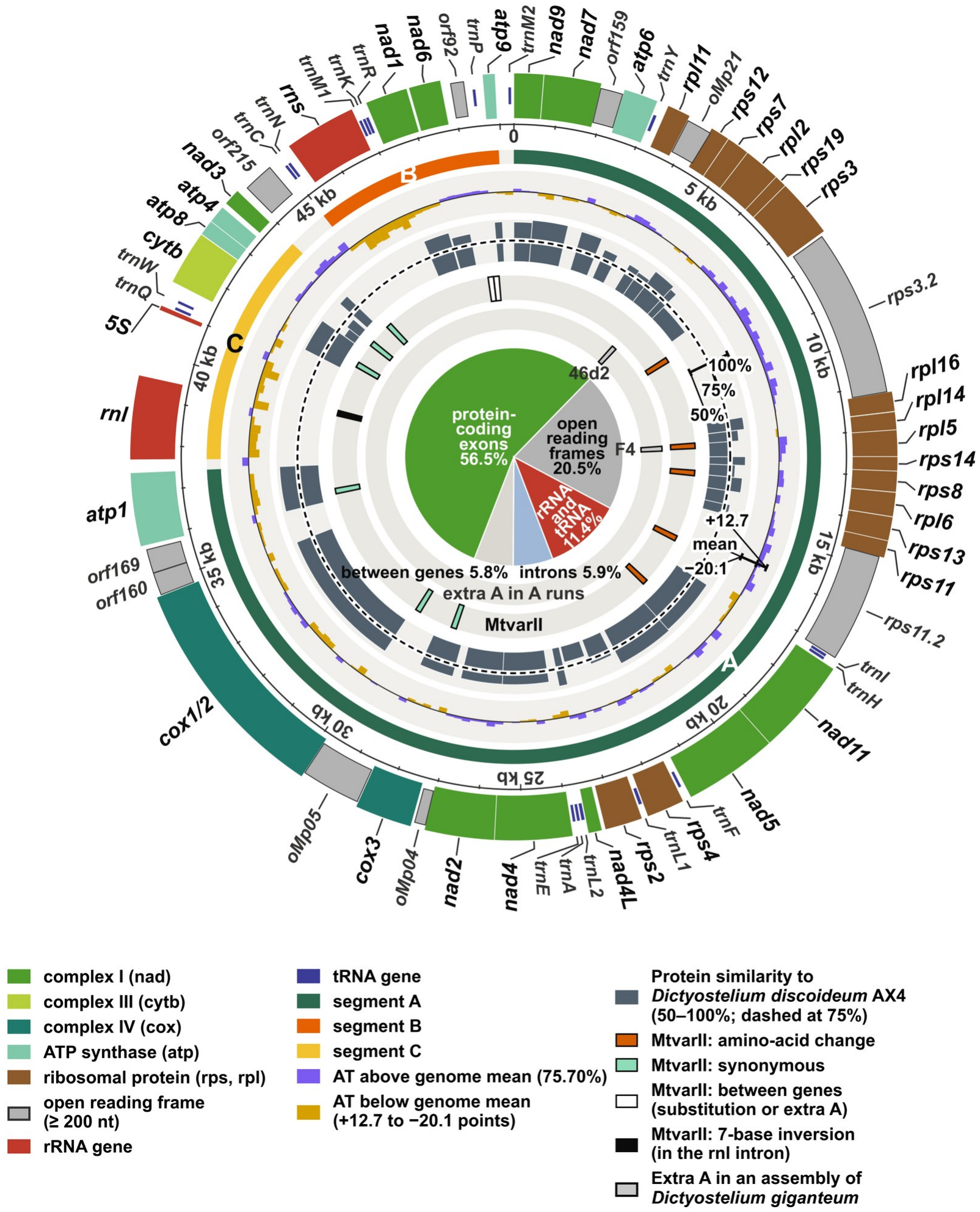
Mitochondrial variant I (MtvarI) of *Dictyostelium giganteum*. After removing the 119-bp overlap at the ends of each contig, the assembled circles are 50,333 bp in 46a3, 46c6, F5, F15 and F16, 50,335 bp in 46d2 and 50,334 bp in F4. The outer track shows 34 protein-coding genes coloured by function (complexes I, III and IV, ATP synthase and ribosomal proteins), 10 additional open reading frames in grey, three rRNA genes in red and 17 tRNA genes in dark blue. The scale marks position in kb from *nad9* around the 50,333-bp circle. The next track shows segments A (dark green), C (yellow) and B (orange) in that order; segment A runs from *nad9* to *atp1*, B from *trnC* to *atp9* and C from *rnl* to *nad3* (Prommarit et al. 2025). In the AT-content track, violet bars extend outward for 250-bp windows (83 bp in the last window) above the genome mean (75.70%, calculated across all bases), and gold bars extend inward for windows below it. The scale runs from −20.1 to +12.7 percentage points relative to the mean. The next track shows the percentage of aligned positions in each protein with identical amino acids or a positive BLOSUM62 score relative to *D. discoideum* AX4 (Online Resource 1, Supplementary Methods 2). Its scale runs from 50% to 100%, with a dashed line at 75%. On the MtvarII track, orange marks amino-acid changes, pale green synonymous substitutions, white differences between genes and black the seven-base inversion in the *rnl* intron. The innermost track marks the extra A in *rpl2* in the 46d2 assembly and in *rpl5* in the F4 assembly in light grey (Online Resource 1, Supplementary Note 3). The central pie chart gives the percentage shares to one decimal place for protein-coding exons, additional open reading frames, RNA genes, introns and DNA between genes (Online Resource 2, Table 1c)

**Table 1.** Three mitochondrial genome variants in *D. giganteum*.

| **Variant** | **Found in** | **Length known** | **Differences from MtvarI** | **Note** |
|---|---|---|---|---|
| MtvarI | all seven strains: alone in 46a3, F4, F5, F15 and F16; with MtvarII in 46c6 and 46d2 | 50,333 bp, complete | – | – |
| MtvarII | 46c6 and 46d2, each with MtvarI | 50,334 bp, complete | 15 differences: 13 base substitutions, one 7-base inversion in the *rnl* intron, one extra A between genes; 5 amino-acid changes | carried by 44.0% of the reads in 46c6 and 78.4% in 46d2 (median over the 13 substitutions) |
| MtvarIII | the RNAseq strain (BioProject PRJNA48443) | 43,468 of the 50,333 positions (86.36%), from RNA reads only | 319 base substitutions in these positions | DNA that is not transcribed, or is covered by fewer than 10 reads, is not seen; insertions and deletions not assessed |

**Table 2.**
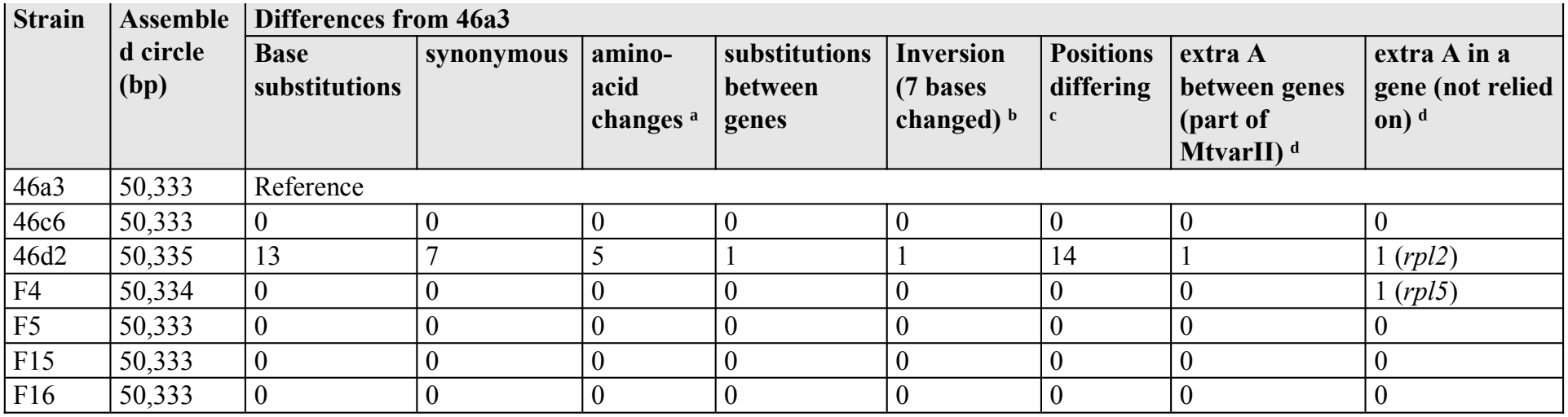
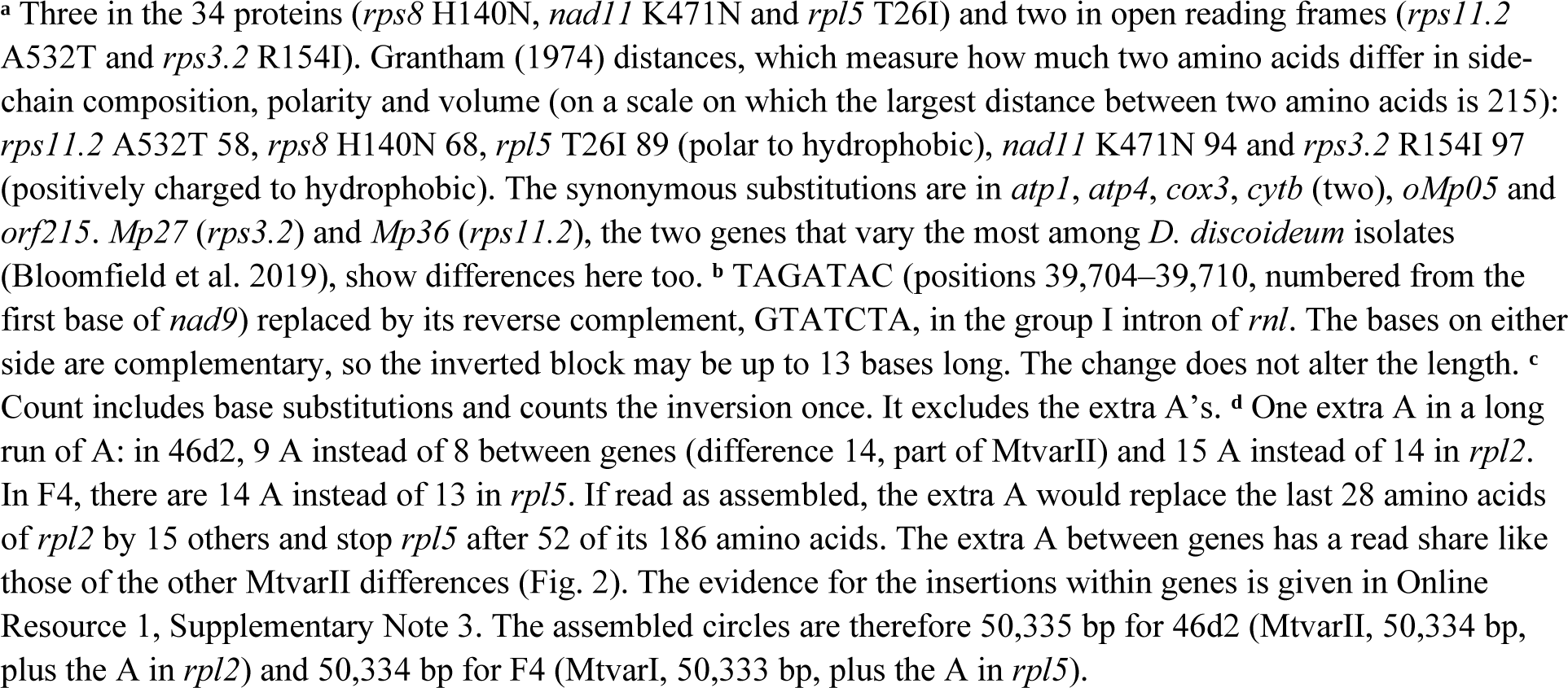
Differences between the assembled mitochondrial genomes of the seven strains. All seven carry MtvarI, and differences are shown relative to it. MtvarII is present only in 46d2 (where it is in the majority) and 46c6 (where it is in the minority). Each assembly shown here follows the majority of the reads in that strain, so that the 46d2 assembly is for MtvarII and the 46c6 assembly for MtvarI. See Fig. 2b and text for details.

| **Strain** | **Assembled circle (bp)** | **Differences from 46a3** |  |  |  |  |  |  |  |
|  |  | **Base substitutions** | **synonymous** | **amino-acid changes<sup>a</sup>** | **substitutions between genes** | **Inversion (7 bases changed)<sup>b</sup>** | **Positions differing<sup>c</sup>** | **extra A between genes (part of MtvarII)<sup>d</sup>** | **extra A in a gene (not relied on)<sup>d</sup>** |
|---|---|---|---|---|---|---|---|---|---|
| 46a3 | 50,333 | Reference |  |  |  |  |  |  |  |
| 46c6 | 50,333 | 0 | 0 | 0 | 0 | 0 | 0 | 0 | 0 |
| 46d2 | 50,335 | 13 | 7 | 5 | 1 | 1 | 14 | 1 | 1 (*rpl2*) |
| F4 | 50,334 | 0 | 0 | 0 | 0 | 0 | 0 | 0 | 1 (*rpl5*) |
| F5 | 50,333 | 0 | 0 | 0 | 0 | 0 | 0 | 0 | 0 |
| F15 | 50,333 | 0 | 0 | 0 | 0 | 0 | 0 | 0 | 0 |
| F16 | 50,333 | 0 | 0 | 0 | 0 | 0 | 0 | 0 | 0 |

**<sup>a</sup>** Three in the 34 proteins (*rps8* H140N, *nad11* K471N and *rpl5* T26I) and two in open reading frames (*rps11.2* A532T and *rps3.2* R154I). Grantham (1974) distances, which measure how much two amino acids differ in side-chain composition, polarity and volume (on a scale on which the largest distance between two amino acids is 215): *rps11.2* A532T 58, *rps8* H140N 68, *rpl5* T26I 89 (polar to hydrophobic), *nad11* K471N 94 and *rps3.2* R154I 97 (positively charged to hydrophobic). The synonymous substitutions are in *atp1*, *atp4*, *cox3*, *cytb* (two), *oMp05* and *orf215*. *Mp27* (*rps3.2*) and *Mp36* (*rps11.2*), the two genes that vary the most among *D. discoideum* isolates (Bloomfield et al. 2019), show differences here too. **<sup>b</sup>** TAGATAC (positions 39,704–39,710, numbered from the first base of *nad9*) replaced by its reverse complement, GTATCTA, in the group I intron of *rnl*. The bases on either side are complementary, so the inverted block may be up to 13 bases long. The change does not alter the length. **<sup>c</sup>** Count includes base substitutions and counts the inversion once. It excludes the extra A’s. **<sup>d</sup>** One extra A in a long run of A: in 46d2, 9 A instead of 8 between genes (difference 14, part of MtvarII) and 15 A instead of 14 in *rpl2*. In F4, there are 14 A instead of 13 in *rpl5*. If read as assembled, the extra A would replace the last 28 amino acids of *rpl2* by 15 others and stop *rpl5* after 52 of its 186 amino acids. The extra A between genes has a read share like those of the other MtvarII differences (Fig. 2). The evidence for the insertions within genes is given in Online Resource 1, Supplementary Note 3. The assembled circles are therefore 50,335 bp for 46d2 (MtvarII, 50,334 bp, plus the A in *rpl2*) and 50,334 bp for F4 (MtvarI, 50,333 bp, plus the A in *rpl5*).

MtvarII differs from MtvarI at 15 positions (differences 1 to 15, numbered from the first base of *nad9*; Fig. 2a): 13 single nucleotide substitutions, an inversion of 7 bases in the intron of *rnl* (TAGATAC replaced by its reverse complement, GTATCTA) and an extra A between genes. At the amino-acid level, the differences between MtvarI and MtvarII imply changes in 3 of the 9,461 amino acids of the 34 proteins (*rps8* H140N, *nad11* K471N and *rpl5* T26I) and in 2 of the 3,447 amino acids of the 10 other open reading frames (*rps3.2* R154I and *rps11.2* A532T; Table 2, footnote a).

**Fig. 2.**
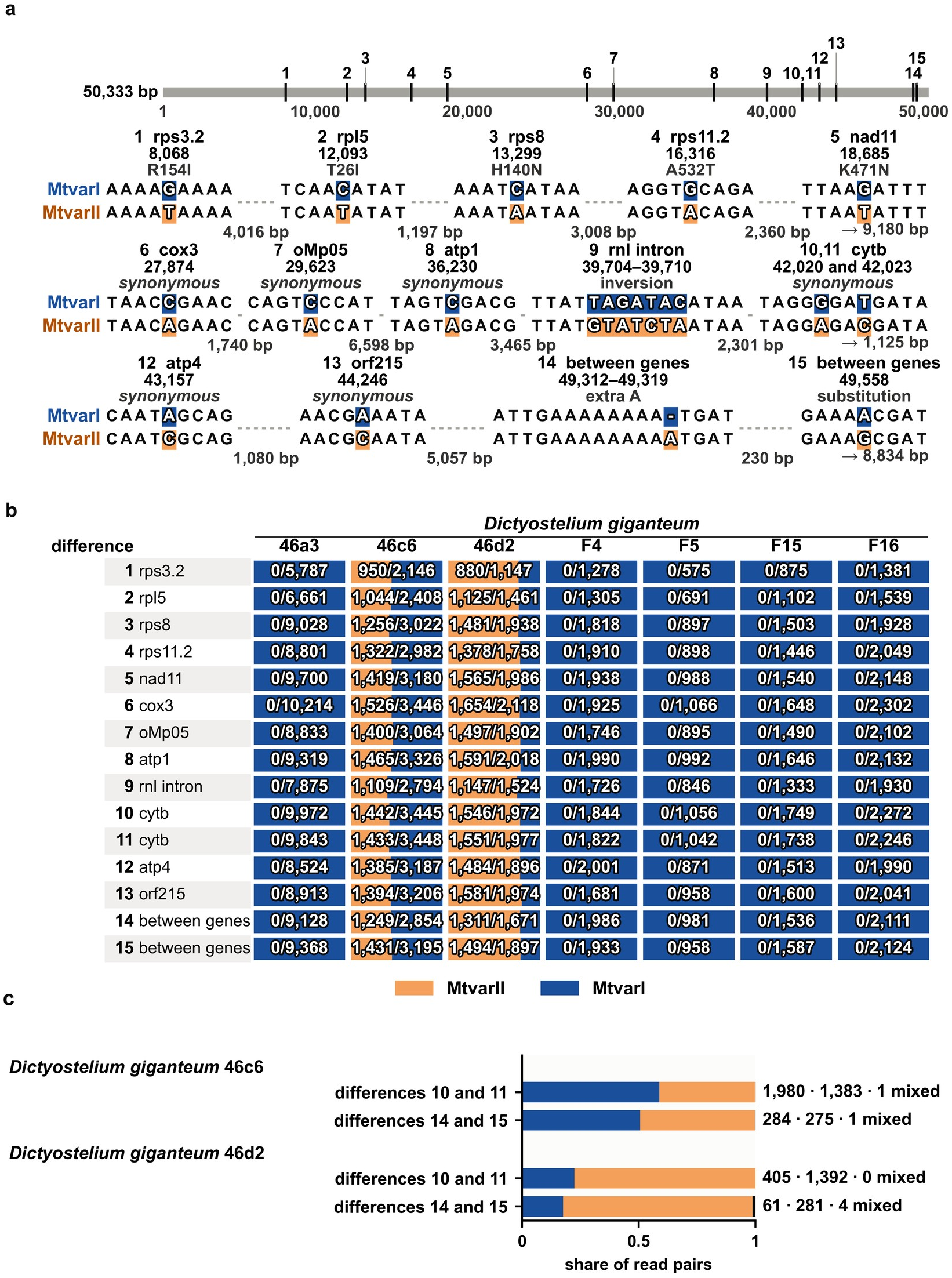
The two mitochondrial variants and their occurrence in strains 46c6 and 46d2. **a** Ticks locate differences 1– 15 on the 50,333-bp MtvarI circle, numbered from the first base of ***nad9***. The aligned windows show the gene or region, coordinates and effect of each difference, with changed bases or the insertion gap marked in blue for MtvarI and orange for MtvarII. Each window includes four flanking bases on either side. The two ***cytb*** substitutions, three bases apart, share a window. Dotted lines and arrows give the lengths of the omitted stretches, including the interval back to difference 1. **b** Rows are numbered differences and columns are strains. Each cell gives the MtvarII read count divided by the sum of the two Mutect2 allele depths, or by filtered read depth where there is no call, with one representative substitution used for the inversion (Online Resource 2, Table 3). Orange is the MtvarII share and blue the remainder. **c** Stacked bars show the fractions of read pairs covering differences 10 and 11 or 14 and 15 in 46c6 and 46d2. Blue marks pairs carrying MtvarI at both differences, orange pairs carrying MtvarII at both and black mixed pairs. Counts to the right follow that order (b) *Transcription of the mitochondrial genome, and a third variant, in RNAseq data.* Publicly available RNAseq data from another *D. giganteum* strain (BioProject PRJNA48443; Sequence Read Archive runs SRR042784 and SRR042785; BCM-HGSC 2010) show which mitochondrial genes are transcribed, and their reads also give most of the mitochondrial sequence of that strain (Online Resource 1, Supplementary Note 10).

**Table 3.** Quantitative comparisons of mitochondrial genomes. Each base was counted only once where features overlap (Online Resource 2, Table 1c). For the length comparison of 19 genomes (Online Resource 1, Supplementary Note 6), we used the assembled circles of our seven strains, nine complete GenBank mitochondrial genomes and the main contigs of the other panel genomes classified as complete on one contig (Online Resource 2, Table 7), although a draft contig may differ in length from the mitochondrial circle. The 19 include our seven strains, five genomes already represented among the nine GenBank records and the AX4 assembly sequence, which is the GenBank reference. See Online Resource 1, Supplementary Note 6. DNA between genes accounts for 26.5% of the *D. giganteum* nuclear genome (Online Resource 2, Table 1c).

| **Feature** | **MtvarI** | **MtvarII** | ***D. discoideum* AX4 (NC_000895.1)** |
|---|---|---|---|
| Genome length (bp) | 50333 | 50334 | 55564 |
| G+C (%) | 24.3% | 24.3% | 27.4% |
| DNA between genes (bp) | 2902 | 2903 | 6193 |
| DNA between genes (% of genome) | 5.8% | 5.8% | 11.1% |
| Introns (number, bp) | 3, 2954 | 3, 2954 | 5, 5704 |
| Protein-coding genes (number, exon bp) | 34, 28426 | 34, 28426 | 34, 28280 |
| RNA genes (number, bp) | 20, 5717 | 20, 5717 | 21, 5896 |
| rRNA genes (number, bp) | 3, 4451 | 3, 4451 | 3, 4555 |
| tRNA genes (number, bp) | 17, 1266 | 17, 1266 | 18, 1341 |
| Further open reading frames (number, bp) | 10, 10334 | 10, 10334 | 4, 9491 |

Shares of the reads: reads carrying the MtvarII base divided by all reads covering the position, from the allele depths of GATK Mutect2 (Fig. 2b). MtvarIII: positions covered by at least 10 RNA reads (Online Resource 2, Table 4).

**Table 4.** AU test of the three conflicts. Each nuclear relationship was forced on the mitochondrial tree, and the best tree found under that constraint was compared with the best unconstrained tree (partitioned model, 10,000 RELL replicates). Fit worse: log-likelihood units below the best tree. p < 0.05: the forced tree fits the mitochondrial data significantly worse than the best tree.

| **Tree** | **Nuclear relationship forced on the mitochondrial tree** | **Fit worse** | **AU test p** |
|---|---|---|---|
| T1 | none: best mitochondrial tree | 0 (best) | 0.99 |
| T2 | conflict A: *D. brefeldianum* and *D. capitatum* outside the *D. discoideum* + *D. giganteum* groups | 147 | < 0.001 |
| T3 | conflict B: *Rostrostelium* (not *Synstelium*) with *Acytostelium* + *Heterostelium* | 43 | 0.014 |
| T4 | conflict C: *D. citrinum* (not *D. dimigraforme*) with *D. discoideum* and *D. cf. discoideum* | 444 | 0.003 |
| T5 | conflicts A and B together | 191 | < 0.001 |
| T6 | the whole nuclear tree | 670 | < 0.001 |

### Common features among the seven D. giganteum mitochondrial genomes

The seven assembled circles are collinear. Each genome aligns end-to-end, as a single block without any rearrangements, with the earlier consensus sequence based on 46a3 (Sharma et al. 2026; CM184272.1; Online Resource 2, Table 2). Each carries the same 54 genes and 10 additional open reading frames on a single strand and in the same segmental arrangement order A (*nad9* to *atp1*) – C (*rnl* to *nad3*) – B (*trnC* to *atp9*) designated in Prommarit et al. (2025) (Fig. 1).

Table 3 displays the salient quantitative differences between MtvarI and MtvarII (which are minor) and between them and the consensus mt genome sequence of *D. discoideum*. As it shows, most of the difference between the mt genomes of *D. giganteum* and *D. discoideum* comes from shorter stretches between genes and lesser intronic DNA.

The 34 protein-coding genes encode subunits of respiratory complexes I (*nad*), III (*cytb*) and IV (*cox*), of ATP synthase (*atp*) and 16 ribosomal proteins (*rps*, *rpl*). The 17 tRNA genes are for 15 amino acids, with two genes each for methionine and leucine (Online Resource 1, Table S1). The two leucine tRNAs have different anticodons (triplets that pair with codons in a messenger RNA), UAA in *trnL1* and UAG in *trnL2*. *cox1* and *cox2* are fused into one gene, *cox1/2*. Of the two methionine tRNA genes, *trnM1* has two structural features associated with bacterial-type initiator tRNA, whereas *trnM2* has neither (Online Resource 1, Supplementary Note 4). *cox1/2* carries two group I introns, both in its *cox1* part, and *rnl* one. Two of the open reading frames are parts of ribosomal protein genes, in an arrangement that is unusual among mitochondrial genomes but found in nearly all dictyostelids (Prommarit et al. 2025). The ribosomal protein S3 gene is split into two reading frames: *rps3* carries the N-terminal part of the protein and *rps3.2* (*Mp27* of *D. discoideum*), a much longer reading frame, its C-terminal domain; in *D. discoideum* the two are transcribed together but not joined by splicing (Iwamoto et al. 1998).

As mentioned, just one strand of each genome, MtvarI and MtvarII, carries the 54 genes (34 protein-coding genes, three rRNA genes and 17 tRNA genes) and the 10 additional open reading frames. The other strand has 13 open reading frames of at least 200 nt, but each overlaps wholly or partly within a gene or open reading frame of the coding strand, and none encodes part of any known protein. These reading frames can arise by chance because the strands are complementary. If the coding strand rarely uses the codons that give stop codons on the opposite strand, long stretches without a stop can form there (see Online Resource 1, Supplementary Note 5 for the codon-use test).

TGA is a stop codon in the standard genetic code, but codes for tryptophan in many mitochondrial genomes, including that of *Acanthamoeba castellanii* (Burger et al. 1995) and the dictyostelid *H. pallidum*, both being amoebozoans (GenBank record based on NCBI translation table 4; Prommarit et al. 2025). In *H. pallidum*, however, these TGA codons may instead be stop codons (Online Resource 1, Supplementary Note 7). In *D. giganteum*, as in other dictyostelids (Ogawa et al. 2000; Heidel and Glöckner 2008), the universal code applies: TGA never occurs inside a reading frame (0/9,461 codons in 34 protein-coding genes and 0/3,447 codons in 10 open reading frames). It is only used as a stop codon in *rps3* and *oMp04* (all other genes end with TAA or TAG, and tryptophan is encoded by TGG; Online Resource 2, Table 1b). The two TGA stop codons are in an ATGA stretch that also contains the ATG start codon of the next reading frame (*rps3.2* and *cox3*, respectively; Online Resource 1, Table S1), and the stop codons that follow them in frame lie within *rps3.2* and *cox3*. (A discussion of stop codons and release factors across the 25 species is in Online Resource 1, Supplementary Note 7.) All 34 protein-coding genes and the other 10 open reading frames start with ATG (Online Resource 1, Table S1).

### Heteroplasmy in the mitochondrial genomes of 46c6 and 46d2

Heteroplasmy is the presence of more than one mitochondrial genome variant in a cell or a lineage of cells. We used the reads from each strain to examine whether its culture carries more than one variant (Online Resource 1, Supplementary Methods 3). In 46c6 and 46d2, the sequences we assign to MtvarII are identical, as are the sequences assigned to MtvarI (GenBank accessions under Data availability). Fig. 2b shows the fraction of reads corresponding to MtvarII at the 15 differences between them. Each one of the 15 identifiable differences between MtvarI and MtvarII is present as an MtvarII base in part of the reads and as an MtvarI base in the rest (41.6% to 45.7% of the reads at the 13 substitutions in 46c6, and in 76.4% to 80.1% of the reads in 46d2; Online Resource 1, Supplementary Note 10). Fig. 2c shows a test of whether the variant MtvarII bases lie together on the same DNA, as expected if MtvarI and MtvarII are two distinct genomes rather than a mixture of differences scattered over many copies. The two reads of a read pair come from one DNA fragment, so a read pair that covers two differences shows which bases lie together on one copy of the genome. Two pairs of differences are close enough for this: differences 14 and 15 (246 bp apart) and differences 10 and 11 (3 bp apart in *cytb*, so that both lie within one read). In both strains, nearly every read pair carries either the MtvarI bases at both differences or the MtvarII bases at both (Online Resource 2, Table 3d). We conclude that MtvarI and MtvarII are two distinct genomes. Strains 46c6 and 46d2 present genuine cases of mitochondrial heteroplasmy, and carry the same two variants in different proportions.

### Differences in mitochondrial genomes at the sequence level

(a) *Mitochondrial against nuclear variation among strains.* The nuclear small subunit (18S) rRNA gene, the nuclear marker used in earlier studies of dictyostelid relationships (Schaap et al. 2006), is complete, as a single copy, in the assembly of each of the seven strains, and its 1,877 bp are identical in all seven (Online Resource 2, Table 2e). Strains cannot be told apart by this marker. What about other nuclear genes and mitochondrial genomes? MtvarI and MtvarII differ at 13 of the 45,157 positions compared (2.879 × 10⁻⁴, or 1 in 3,474; runs of five or more identical bases excluded), the largest difference between two mitochondrial genomes in our strains. The strain pairs fall into two classes. Pairs among the five strains that carry only MtvarI have no mitochondrial differences.

Among the strains of a species, has the mitochondrial genome changed more or less than the nuclear genome? We compared the same 24,381,947 nuclear positions in all 21 pairs of strains, including 19,282,855 positions in protein-coding exons. For each pair we divided the mitochondrial differences per site by the nuclear differences per site. The ratio was 0 for the 10 pairs among the five strains that carry only MtvarI and ranged from 0.1459 to 0.3789 for the 11 pairs that include 46c6 or 46d2. Because 46c6 and 46d2 each carry both MtvarI and MtvarII, the ratio for these 11 pairs is an expected value: its numerator is the average number of mitochondrial differences per site between two mitochondrial genomes drawn at random, one from each strain, calculated from the share of reads carrying MtvarII in each strain (Online Resource 1, Table S2).

In *D. discoideum* the ratios were 2.440 for AX4–CR116C, 2.487 for AX4–OT3A and 2.693 for CR116C–OT3A (Online Resource 1, Table S2). In *D. citrinum* the mean ratio was 2.496 (s.d. 0.9272). That comparison covered 20,478 of the 61,224 mitochondrial positions. The ratios describe differences that have accumulated since the strains separated. The lowest ratio in *D. discoideum* (2.440) is 6.44 times the highest ratio in *D. giganteum* (0.3789 for 46a3–46c6, though the single sample makes it impossible to draw any inference). Between species (nuclear DNA aligned with Progressive Cactus), for four pairs of closest relatives, the ratio of mitochondrial to nuclear substitutions per compared site is 0.7059 for *D. giganteum* and *D. gargantuum*, 0.7550 for *D. brefeldianum* and *D. capitatum*, 1.178 for *D. discoideum* and *D. citrinum*, and 0.9321 for *D. firmibasis* and *D. intermedium* (Online Resource 1, Table S2). Their mitochondrial DNA has diverged less than nuclear DNA in three pairs, and more in one, namely *D. discoideum* and *D. citrinum*.

The read depth falls to zero at positions between *atp1* and *rnl* and then rises steeply near GAGGGAAAA, which begins 35 nucleotides before *rnl*; this is the sequence at which transcription starts in *D. discoideum* (Barth et al. 2001; Le et al. 2009) (Online Resource 2, Table 4c). Every one of the 34 mitochondrial protein-coding genes is transcribed, and the read pairs per kb differ 431.1-fold between genes (Online Resource 1, Fig. S2a). Among the 34, *atp9*, *atp1*, *cox3*, *cox1/2*, *cytb* and *nad7* have the most read pairs per kb, and the ribosomal protein genes *rps11*, *rpl5* and *rps8* the fewest. Seven of the 10 open reading frames are transcribed as well. Their expression ranged from 0.99 times that of *rps11* for *oMp21* to 58.5 times that of *rps11* for *orf169*. Among protein-coding genes, *rps11* had the fewest read pairs per kb, with *atp9* having 431.1 times as many (Online Resource 2, Table 4b). No read pairs were assigned to the remaining three, *orf92*, *orf160* and *orf215*. The genome has three introns, two in *cox1/2* and one in *rnl*. All three are spliced out: the number of reads covering a position (read depth) has a median of 0 and 29 in the two *cox1/2* introns, against 2,152, 3,577 and 3,360 in the three exons (Online Resource 1, Fig. S2b), and of 3 in the *rnl* intron, against 204,185 and 261,890 on either side.

The RNAseq strain enables us to identify a third mitochondrial genome variant, which we call MtvarIII. Over the 86.36% of the genome covered by at least 10 reads (43,468 of the 50,333 positions), which include all 34 protein-coding genes (23 over their whole coding sequence and 11 in part), MtvarIII differs from MtvarI at 319 positions (1 in 136, or 0.73%); all are single-base substitutions. We report substitutions at covered reference positions because the RNA reads sample only transcribed regions and we had no genomic reads from this strain to validate insertions or deletions. Of the 319, 174 lie in protein-coding genes (37 of them change an amino acid), 101 in open reading frames (56 change an amino acid), 13 in the *cox1/2* introns, 6 in rRNA genes, 2 in tRNA genes and 23 between genes (Online Resource 2, Table 4). That is 24.5 times the 13 base substitutions between MtvarII and MtvarI. This understates the difference, because 6,865 of the 50,333 positions (13.64%), most of them in open reading frames, introns and DNA between genes, were not seen in the RNA data (Online Resource 2, Table 4). In the protein-coding genes alone, MtvarIII differs from MtvarI at 174 of the 27,553 positions seen (1 in 158, or 0.63%). In the codon alignments with MtvarI, *D. gargantuum* differed at 6.3% of the protein-coding positions compared (1 in 15.8 across 33 genes), and *D. discoideum* differed at 17.1% (1 in 5.9 across 34 genes). The *D. gargantuum nad11* copy was a fragment and was excluded (Online Resource 2, Table 4).

### Dictyostelid mitochondrial genomes across species

a. *Basic features.* The mitochondrial genome of *Acanthamoeba castellanii* (Burger et al. 1995) was used as an outgroup while making interspecies comparisons among the dictyostelids. In 19 of the 36 genomes, of 13 species (*D. giganteum*, with its seven strains, and 12 others), one contig carries genes of all three segments in one circular order and at least 30 of the 34 protein-coding genes; we call these genomes complete on one contig (Online Resource 2, Table 7a; a few further genes may lie on other contigs, as *rps11* does in *Synstelium polycarpum*). As in *D. giganteum* (Fig. 1), all genes on the main contig (protein-coding, rRNA and tRNA genes) lie on one strand in each of the 19 mitochondrial genomes complete on one contig (Online Resource 2, Table 7). The segment order was determined for all 36 dictyostelid mitochondrial genomes (Fig. 3). It is A–C–B in every *Dictyostelium* species (22 genomes of 11 species), and A–B–C in every other genus (14 genomes, each of a different species). *Polysphondylium violaceum*, although a member of the Dictyosteliaceae, keeps the ancestral order A–B–C, as does *Porphyrostelium purpureum*, so that within that family the order A–C–B marks the genus *Dictyostelium* exactly. The order of protein-coding and rRNA genes is conserved within each segment: it is the same in 18 of the 19 genomes complete on one contig, whichever the order of the segments, the exception being *Rostrostelium ellipticum*, in which *nad6* precedes *nad1* and *cytb* has moved to the start of segment C (Online Resource 2, Table 7). Of the 17 tRNA genes of *D. giganteum*, 11 lie between the same two protein-coding or rRNA genes in at least 15 of the 19 genomes complete on one contig. Of the other six, *trnC* and *trnN* lie just before *rns*, at the start of segment B, wherever segment B lies (except *trnC* in *R. ellipticum*, which lies between *cytb* and *rnl*), and *trnY* varies among genera. The remaining three, *trnM2*, *trnP* and *trnI*, lie in *Dictyostelium* species at places different from those in every other genus, and each lies where two segments meet in one of the two arrangements: *trnM2* between *atp9* and *nad9* (where B meets A) in *Dictyostelium*, and *trnP* and *trnI* between *atp9* and *rnl* (where B meets C) in *Cavenderia*, *Synstelium* and *Heterostelium* (Online Resource 2, Table 7). (The ratios of amino-acid-changing to silent substitution rates (dN/dS) across the 25 species are discussed in Online Resource 1, Supplementary Note 8 and shown in Online Resource 1, Fig. S3.)
b. *Nuclear copies of mitochondrial DNA (NUMTs).* We accepted that there was a NUMT only if the relevant contig carried at least 2 kb of nuclear DNA, because a stretch of mitochondrial DNA on a contig of its own could be a piece of the mitochondrial genome itself or of a contaminant (Online Resource 1, Supplementary Note 10). NUMTs were sought in the 34 of the 36 genomes that have a nuclear assembly (23 species). 62 NUMTs were confirmed, in 18 of the 34 genomes (13 species) (44,763 bp in all; Online Resource 1, Fig. S4; median length 210.5 bp, range 40 to 4,668 bp; Online Resource 2, Table 9). No NUMTs were identified in any of the seven *D. giganteum* strains or in *D. firmibasis* and *D. intermedium*. There were 42 in *D. discoideum*, *D. cf. discoideum*, *D. citrinum* and *D. dimigraforme*, 14 in the four species closest to *D. giganteum* in the mitochondrial tree (*D. gargantuum* 4, *D. rosarium* 7, *D. brefeldianum* 2 and *D. capitatum* 1; Fig. 4), and 6 in other genera.
c. *Open reading frames and introns.* Besides the 34 protein-coding genes, dictyostelid mitochondrial genomes carry open reading frames of unknown function; three of them (*oMp04*, *oMp05* and *oMp21*) belong to the conserved core of Prommarit et al. (2025), and *rps3.2* and *rps11.2* occur in most species. Neither is annotated in the *D. intermedium* mitochondrial record (NC_058586.1). At the corresponding loci in *D. intermedium*, the longest candidate reading frames were 229 codons for *rps3.2* and 131 for *rps11.2*, respectively 967 and 647 codons shorter than in *D. giganteum* 46a3 (code release, data_tables/orf_lengths_by_place.tsv). *D. giganteum* carries all five (Online Resource 1, Table S1) and five further ones (*orf92*, *orf159*, *orf160*, *orf169* and *orf215*). Their sequences are identical in the seven strains except for the amino-acid changes previously alluded to in *rps3.2* and *rps11.2* of MtvarII and silent differences in *oMp05* and *orf215*. A search of protein domain families recognises three of the ten, *rps3.2* (C-terminal domain of ribosomal protein S3), *orf92* (LAGLIDADG homing endonuclease) and, weakly, *oMp04* (two domains of unknown function) (Online Resource 2, Table 10). Across dictyostelids, the 19 mitochondrial genomes complete on one contig carry 0 to 6 group I introns: none in *H. album* and *H. multicystogenum*, 6 in *Synstelium polycarpum* and 5 each in *D. discoideum* and *D. intermedium*. *D. giganteum* has 3, two in *cox1/2*, each with a LAGLIDADG homing-endonuclease reading frame, and one in *rnl* without one (Online Resource 2, Table 10d). The two intron reading frames are not among the 10 open reading frames, which lie outside genes. (A discussion of the distribution of group I introns in *cox1/2* across the 25 species is in Online Resource 1, Supplementary Note 9.)
d. *Phylogenetic inferences.* A maximum-likelihood tree was constructed from 34 concatenated mitochondrial proteins (Online Resource 1, Fig. S5). It comprised 37 genomes (the 36 dictyostelid genomes, of 25 species, and the outgroup *A. castellanii*) and made use of 8,420 amino-acid positions, with genes combined into 6 partitions with their own substitution models (Online Resource 1, Supplementary Methods 7). Of its 34 internal branches, five lie among the seven *D. giganteum* genomes (six of these genomes have identical proteins, and the seventh, 46d2, differs at two of the aligned positions; the third amino-acid change of MtvarII, *rpl5* T26I, lies in a position removed by trimming); these five branches have no measurable length (less than 3 × 10⁻⁶ substitutions per position), so that the order of the strains is arbitrary. Of the other 29, 22 are recovered in at least 95% of the ultrafast bootstrap replicates. The tree recovers the families of the classification of Baldauf et al. (2026): the Dictyosteliaceae (*Polysphondylium*, *Porphyrostelium* and *Dictyostelium*; 99% support), and the Acytosteliaceae (*Synstelium*, *Rostrostelium*, *Acytostelium* and *Heterostelium*; 100%). In the classification of Sheikh et al. (2018), *Cavenderia* corresponds to group 1 and *Dictyostelium* to group 4. Each forms a clade with 100% ultrafast bootstrap support. The *D. giganteum* group comprises *D. giganteum*, *D. gargantuum*, *D. rosarium*, *D. brefeldianum* and *D. capitatum*, and has 100% support; *Porphyrostelium purpureum* falls outside it. The *D. discoideum* group comprises *D. discoideum*, *D. cf. discoideum*, *D. dimigraforme*, *D. citrinum*, *D. firmibasis* and *D. intermedium*, and also has 100% support. As expected from sequence similarities, all seven *D. giganteum* strains form one cluster (100% support) with no structure within it.

We compared phylogenies derived from mitochondrial and nuclear genomes. The comparison was made on the basis of the 34 genomes, of 23 species, present in both trees; the nuclear tree was derived from 219 nuclear BUSCO genes, each complete and in single copy in at least 35 of the 38 assemblies (25 species), with 120,340 aligned amino-acid positions. Fig. 4 shows the two trees side by side, with lines joining the same genome. On the 34 genomes, each tree has 31 internal branches (groupings). Of these, 21 are in both trees, and 10 in each tree are not in the other. Of the 10 found only in the mitochondrial tree, five lie among the *D. giganteum* strains, whose mitochondrial proteins are identical or differ at two positions, so that the order of the strains is arbitrary; two have bootstrap support below 95% (orange in Fig. 4); and three, well supported in both trees, are the conflicts A, B and C (Online Resource 2, Table 11c, d). The following conflicts between the two trees are apparent (Fig. 4, red): (A) *D. brefeldianum* and *D. capitatum* fall within the *D. giganteum* group in the mitochondrial tree, but outside the *D. discoideum* + *D. giganteum* groups in the nuclear tree; (B) the genus *Synstelium* joins *Acytostelium* + *Heterostelium* in the mitochondrial tree, whereas *Rostrostelium* does so in the nuclear tree; and (C) *D. dimigraforme* groups with *D. discoideum* and *D. cf. discoideum* in the mitochondrial tree (100% support), but *D. citrinum* does so in the nuclear tree (100%). When each nuclear relationship is forced onto the mitochondrial tree, the forced tree fits the mitochondrial data significantly worse than the best tree (AU test, p ≤ 0.014; Table 4). 11 of the 37 sequences differ in amino-acid composition from the average, but the mitochondrial groupings of all three conflicts are recovered again, with 97–100% bootstrap support, when the amino acids are grouped into six classes of similar residues (Dayhoff-6, Online Resource 1, Supplementary Note 1).

**Fig. 3.**
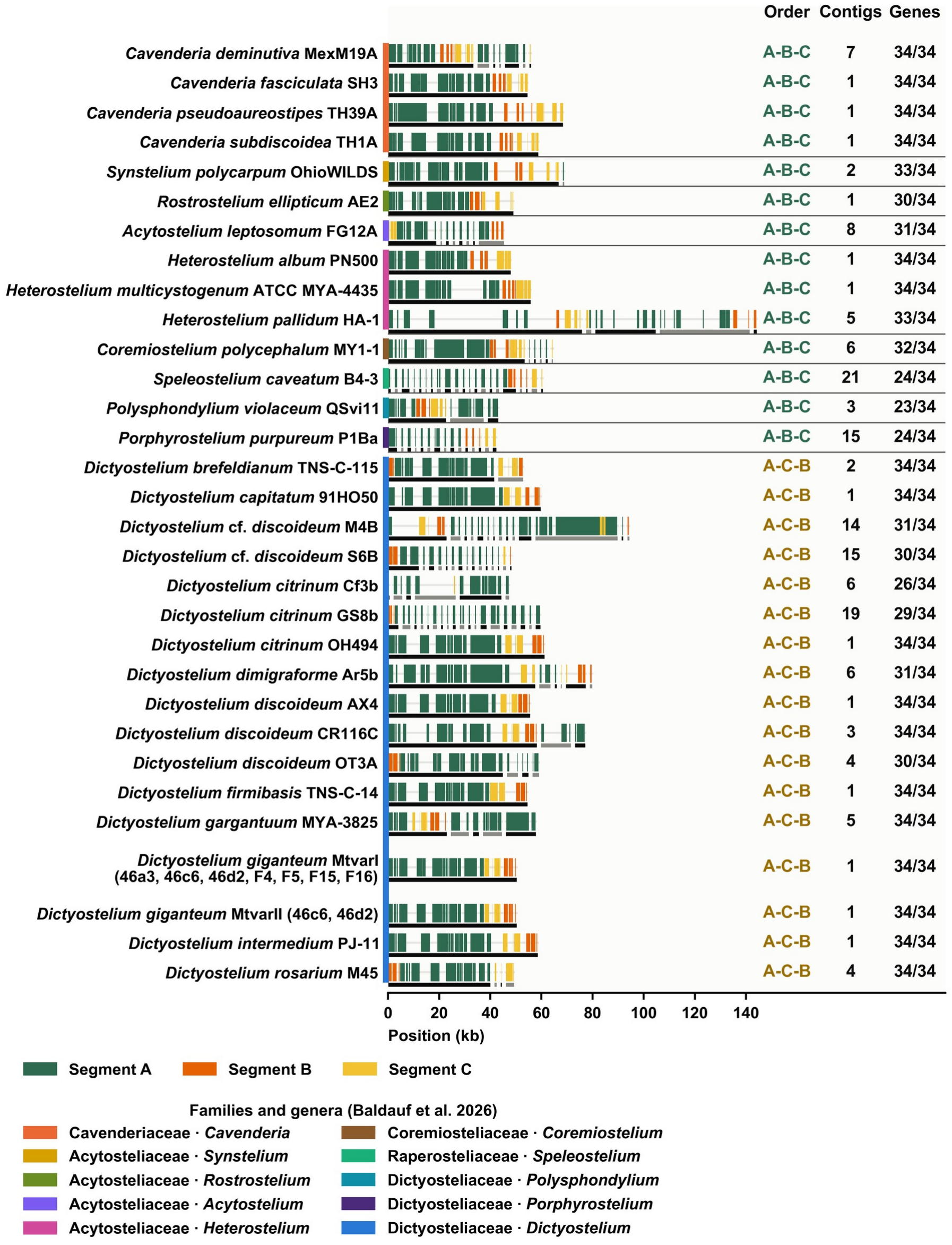
Segment order in dictyostelid mitochondrial genomes. The 36 genomes occupy 31 rows. MtvarI is drawn from the 46a3 circle and MtvarII from the 46d2 circle, with the strains carrying each variant in parentheses. The other 29 genomes each occupy one row. Coloured bands at left identify the taxonomic groups. The key gives the families and genera of Baldauf et al. (2026). Rectangles show protein-coding and rRNA genes on the kb scale. Segment A is dark green, B is orange and C is yellow. Alternating black and grey underlines distinguish successive contigs carrying these genes. A contig spanning all three segments is drawn first, starting at *nad9* when present. Further contigs are shown as spans around the plotted genes. For draft assemblies, the kb axis measures the displayed contig spans and the gaps between them. The columns at right give the inferred segment order, the number of contigs drawn and the number of protein-coding genes placed out of 34 (Online Resource 2, Table 7)

**Fig. 4.**
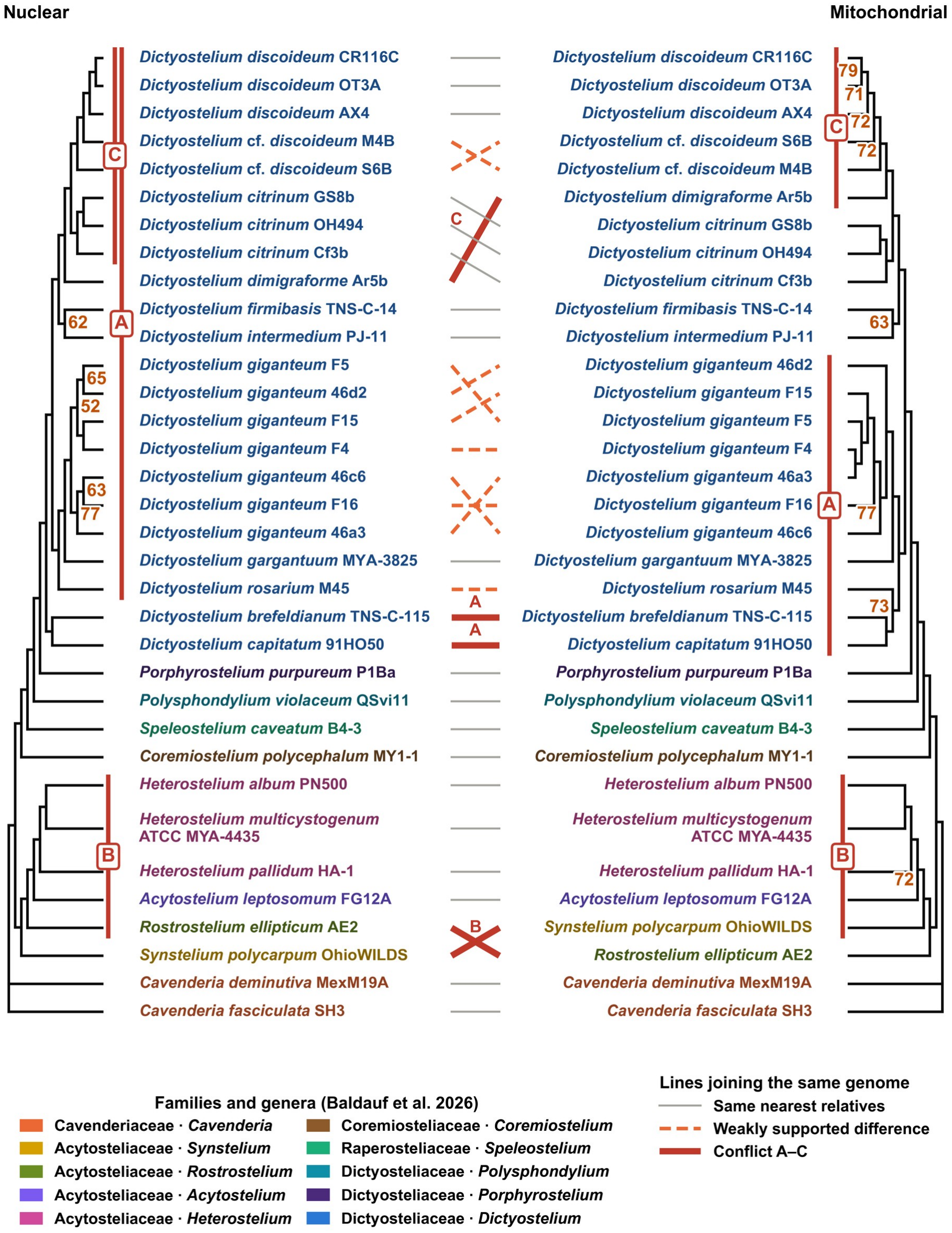
Nuclear and mitochondrial phylogenies of the 34 dictyostelid genomes (23 species) shared by the two trees. The nuclear tree (left) uses amino-acid sequences from 219 single-copy genes and the mitochondrial tree (right) from 34 protein-coding genes. Both trees are rooted on ***Cavenderia*** (***C. deminutiva*** MexM19A and ***C. fasciculata*** SH3) and show topology, with orange numbers giving ultrafast bootstrap percentages below 95%. Name colours follow the taxonomic key. The key gives the families and genera of Baldauf et al. (2026). Lines join the same genome across trees. Thin solid grey lines mark agreement on nearest relatives. Dashed orange lines mark differences involving weakly supported branches. Thick solid red lines identify genomes involved in conflicts A– C, and the red bars beside each tree mark the conflicting groups. The order of the seven *D. giganteum* strains is unresolved in the mitochondrial tree

## Discussion

The importance of using whole mitochondrial genomes, instead of single genes, for comparing mitochondrial DNA sequences in amoebozoans was brought out by Fučíková and Lahr (2016). They found that between the two complete mitochondrial genomes then available for each of two amoebozoan species, *Acanthamoeba castellanii* and *Vermamoeba vermiformis*, there was extensive divergence at the genome level (*A. castellanii* 16.4% divergence at the nucleotide level and 10.4% at the amino-acid level; *V. vermiformis* 21.6% and 13.1%), while the small subunit rDNA sequences were similar to within 1%. In the seven strains of *D. giganteum* studied by us, the nuclear small subunit rDNA is identical in all seven strains (Online Resource 2, Table 2e), and the mitochondrial genome sequences are more similar than in the two amoebozoans cited above (0.03% of nucleotide positions and 0.03% of amino-acid positions in the 34 proteins; Table 1; Table 2). The RNAseq strain (MtvarIII) differs from MtvarI at 0.73% of the mitochondrial positions covered by at least 10 reads (Table 1). Mitochondrial and nuclear DNA also differ in how much they vary among strains and in the trees they give (Online Resource 1, Table S2; Fig. 4). The seven strains come from one forest. Reads from pooled cells cannot show whether every cell of 46c6 and 46d2 carries both variants or whether the cultures are mixtures of cells that carry one or both. Of the 62 NUMTs found in other dictyostelids, 38 reach the end of their contig, so some may be joins made during assembly. We proceed to discuss the implications of these and related points.

### Segment order and synteny

In all the dictyostelid genomes complete on one contig, the mitochondrial genes on that contig lie on one strand (Online Resource 2, Table 7), as they do in the outgroup, *A. castellanii* strain Neff (Burger et al. 1995). This suggests that single-strand organisation is ancestral for dictyostelids. It is not general among mitochondrial genomes, however: another isolate of *A. castellanii*, BCP-EM3VF21-1, carries genes on both strands (Bondarenko et al. 2019), as do the gene-rich mitochondrial genome of the jakobid flagellate *Reclinomonas americana* (Lang et al. 1997) and bacterial chromosomes (Tomasch et al. 2024). Starting from the A–B–C arrangement, which is found in every other genus, including *Polysphondylium* and *Porphyrostelium* in the same family, the exchange of segments B and C is likely to have arisen after *D. discoideum* and *P. purpureum* separated about 400 million years ago (Sucgang et al. 2011), resulting in A–C–B being the mitochondrial genome signature of the genus *Dictyostelium* (Fig. 3; Online Resource 1, Fig. S5; Heidel and Glöckner 2008; Prommarit et al. 2025).

Within each segment the protein-coding and rRNA genes keep the same order (synteny) in all the complete genomes but that of *Rostrostelium ellipticum* (Fig. 3). Iwamoto et al. (1998, their Fig. 2) showed that the ribosomal protein genes of *D. discoideum* (*rps12* to *rps11*, in segment A) lie in an order similar to that of the bacterial ribosomal-protein operons and of *A. castellanii*, as Lang et al. (1997) showed for *Reclinomonas americana*; the *D. giganteum* genome retains the same order. The tRNA genes, by contrast, move: the three that distinguish *Dictyostelium* from the other genera all lie where segments meet (Online Resource 2, Table 7), that is, where the genome would have been broken and rejoined when segments B and C changed places. Both observations fit the suggestion of Heidel and Glöckner (2008) that recombination, perhaps aided by the tRNA genes at the ends of the segments, brought about the exchange.

### Heteroplasmy

Mitochondrial heteroplasmy, as seen in 46c6 and 46d2, is consistent with more than one mitochondrion passing from one cell to another during asexual fusion, or being retained when a zygote is formed. Because the two strains carry the same MtvarI and the same MtvarII (Fig. 2), the mixture did not arise separately in each by mutation. Either the two strains descend from one heteroplasmic ancestor, which is possible for strains isolated from soil 10 cm apart, or each received the second variant from cells that carried it. The mixture is not an artefact of nuclear copies of mitochondrial DNA, which can be mistaken for heteroplasmic variants (Bensasson et al. 2001): *D. giganteum* has no such copy under our criterion, and MtvarII is carried by a large share of the reads in both strains (Table 1). Both strains were sub-cloned after isolation and are still heteroplasmic, so the two variants persist through many divisions, in different proportions in the two strains; whether the proportions are stable we do not know. Also, because our reads come from many cells, a culture in which every cell carries both variants cannot be told from one in which cells with only one variant have arisen by segregation.

### Maintenance of near-uniform mitochondrial genomes in *D. giganteum*

Mehdiabadi et al. (2010) also found little variation in nuclear ribosomal DNA among 24 *D. giganteum* strains from five US states and attributed it to widespread dispersal, which could also explain our findings. Douglas et al. (2011) found little overall mitochondrial differentiation among most North American *D. discoideum* populations (they sequenced only 2.5 kb of mitochondrial DNA).

Bloomfield et al. (2019) suggested that triparental inheritance, in which the zygote carries nuclear genomes from two parents and the mitochondrial genome from a third, could be a reflection of selection on the mitochondrial genome to ensure its own propagation. In *D. giganteum*, the near-uniformity among strains (Table 1; Fig. 2) leaves little scope for such selection to act. The uniformity could itself be the result of selection in the past, of course, and MtvarI and MtvarII could compete in matings involving 46c6 and 46d2. It appears unlikely that differences in mitochondrial DNA sequence can explain the fitness-related consequences seen when these strains are mixed pairwise (Sathe et al. 2014; Sathe and Nanjundiah 2018).

Almost nothing is known about how mitochondria are inherited in *D. giganteum*, but it would not be far-fetched to think that triparental inheritance, anastomosis and cell fusions, all reported in *D. discoideum*, happen here too (Huffman et al. 1962; Katz and Sussman 1972; Hedgethorne et al. 2017; Bloomfield et al. 2019). In anastomosis, cells connect by a cytoplasmic bridge. If variants are brought together in *D. giganteum* as well, they must be removed about as fast as they arrive.

We see three candidate processes. One parent’s mitochondrial DNA could be eliminated after mating, as proposed for *H. pallidum* and observed in *Physarum polycephalum* (Mirfakhrai et al. 1990; Moriyama and Kawano 2003). Variants could be lost by chance when only a few mitochondrial genomes pass to each daughter cell (vegetative segregation), or when fewer copies are transmitted across generations than for nuclear genomes (Birky et al. 1983, 1989; Birky 2001). Finally, a variant that spreads at the expense of others can sweep through a population (Bazin et al. 2006; Bloomfield et al. 2019). These processes predict, respectively, progeny carrying only one parent’s variant, progeny that lose either variant at random, or an increase in the same variant regardless of which parent carried it. The present data do not distinguish between the alternatives.

### Variation in nuclear and mitochondrial genomes compared

Relative to the nuclear genome, mitochondrial DNA varies far less among strains of *D. giganteum* than among strains of *D. discoideum* or *D. citrinum* (Online Resource 1, Table S2). In a mutation-accumulation experiment on *D. discoideum*, Saxer et al. (2012) estimated 6.76 × 10⁻⁹ new mutations per mitochondrial site per generation and 2.9 × 10⁻¹¹ per nuclear site, a 233-fold difference. A higher mitochondrial mutation rate can help explain why mitochondrial DNA has accumulated more differences per site than nuclear DNA between the strains. The strain comparisons measure differences that have persisted since the strains separated. Their ratios can also reflect processes that retain or remove variants. The three *D. discoideum* strains come from the USA, Costa Rica and Mexico (Online Resource 2, Table 5) and ours from one forest, which could contribute to the difference; the present data cannot tell whether it does. The low ratios in *D. giganteum* are what the processes proposed to explain the near-uniform mitochondrial genomes would produce, if they remove mitochondrial variants faster than nuclear ones. Mt genes exhibit lesser variation vis-à-vis nuclear genes in dictyostelids when they are compared with mycetozoa or amoebozoans generally, though the absolute variation can be more or less (Heidel and Glöckner 2008; Miller 2014; Fučíková and Lahr 2016).

### Mitochondrial DNA sequences in the nucleus (NUMTs)

The presence of full-length nuclear copies alongside mitochondrial copies gives no evidence that these genes have been relocated to the nucleus. The assemblies cannot show which copies are expressed (Online Resource 2, Table 9). None of the eight complete dictyostelid mitochondrial genomes in our GenBank reference panel is annotated with a succinate dehydrogenase (*sdh*) gene, including those of *Cavenderia*, the earliest-branching genus (accessions in Online Resource 1, Supplementary Methods 1). Their presence in the mitochondrial genome of *Reclinomonas americana* (Lang et al. 1997) suggests that the loss from mitochondrial DNA predates the common ancestor of the dictyostelids.

### Mitochondrial and nuclear phylogenies

The discordances between phylogenies inferred from the two sets of genes (Fig. 4) may reflect incomplete sorting of ancestral mitochondrial variants or ancient transfer of mitochondria between lineages; our data cannot distinguish between them. The AU tests show that the conflicts do not arise because the mitochondrial genes carry too little information to decide between the trees, and differences in amino-acid composition are unlikely to explain them, since they remain after Dayhoff recoding (Table 4; Online Resource 1, Supplementary Note 1). Conflict B may be explained by the suggestion made in Baldauf et al. (2026), that the *Rostrostelium* nuclear genome is a mosaic. 35.5% of the nuclear genes in their analysis strongly support placements with other genera, perhaps through gene transfer or hybridisation (Online Resource 1, Supplementary Note 1).

### Transcription

The mitochondrial transcripts of the RNAseq strain differ widely in abundance between protein-coding genes, those of *atp9*, *atp1*, *cox3*, *cox1/2*, *cytb* and *nad7* being the most abundant (Online Resource 1, Fig. S2a). The rise in transcription between *atp1* and *rnl* is consistent with a single transcription start sequence in *D. giganteum*, as previously conjectured for *D. discoideum* as well (Le et al. 2009), although RNA processing could also cause it. If the entire mt genome is transcribed as a precursor in *D. giganteum*, it means that the differences seen are post-transcriptional in origin, on account of processing and RNA stability, rather than because of separate promoters (Online Resource 2, Table 4). All 34 protein-coding genes are transcribed and have housekeeping functions (respiratory chain, ATP synthase, mitochondrial ribosome); of the three open reading frames with no assigned read pairs, one, *orf92*, resembles a homing endonuclease, the gene of a mobile element rather than of the cell (Online Resource 1, Fig. S2a; Online Resource 2, Table 10). The library was selected for polyadenylated RNA, so the large share of mitochondrial rRNA more probably reflects capture of its internal A-rich stretches than its cellular abundance.

## Supporting information

Online Resource 1

Online Resource 2

## Acknowledgements

Illumina reads, those of six strains used previously for arriving at a consensus nuclear genome (Sharma et al. 2026), were generated using services from the BioIT Centre at the Institute of Bioinformatics and Applied Biotechnology, Bengaluru.

## Supplementary Information

**Online Resource 1** Supplementary methods, notes, tables and figures

**Online Resource 2** Workbook of mitochondrial genome annotations and comparative analyses

## Statements and Declarations

### Author contributions

Vidyanand Nanjundiah and Kishan Kurpati conceived the study. Kishan Kurpati was responsible for the bioinformatic analyses. Aditya Sharma and Kumari Khushi generated the genome assemblies, and along with Bibha Choudhary and Jayarama S. Kadandale, contributed to discussions and interpretation. All authors read and approved the final manuscript.

### Data availability

Reads for six strains are available under NCBI BioProject PRJNA1436167 (SRR37657079–SRR37657084). The 46a3 mitochondrial contig is available in GenBank (CM184272.1). The 46d2 reads are deposited under the same BioProject (SRR42293544) and will be released on publication. The annotated mitochondrial genomes are available in GenBank: MtvarI of 46a3 (QB532859), 46c6 (QB532860), F4 (QB532862), F5 (QB532863), F15 (QB532864), F16 (QB532865) and 46d2 (QB532867), and MtvarII of 46d2 (QB532861) and 46c6 (QB532866).

The second variant of 46c6 (QB532866) and that of 46d2 (QB532867) were reconstructed from reads. The seven assemblies have been submitted to NCBI (BioProject PRJNA1436167), and their accessions will be added in a revised version of this preprint. In the GenBank records of 46d2 and F4, the extra A in *rpl2* and in *rpl5*, respectively, has been removed (Online Resource 1, Supplementary Note 3), so that these sequences are identical to MtvarII and MtvarI.

### Code availability

The code used in this study is available on Zenodo (https://doi.org/10.5281/zenodo.25126533).

