## Supplementary material for "A comparative analysis of the mitochondrial genome of *Dictyostelium giganteum*": Online Resource 1

### Online Resource 1. A comparative analysis of the mitochondrial genome of *Dictyostelium giganteum*

Corresponding author: Vidyanand Nanjundiah, Centre for Human Genetics, Electronic City (Phase I), Bengaluru 560100, India; vidyan@alumni.iisc.ac.in


#### CONTENTS



- **Supplementary Methods** ... **2**
  - Supplementary Methods 1. Strains, genomes and assemblies ... 2
  - Supplementary Methods 2. Annotation of the *D. giganteum* mitochondrial genomes ... 2
  - Supplementary Methods 3. Reads and RNA sequencing ... 3
  - Supplementary Methods 4. Other dictyostelids and choice among gene copies ... 3
  - Supplementary Methods 5. Search for NUMTs ... 4
  - Supplementary Methods 6. Mitochondrial against nuclear differences ... 5
  - Supplementary Methods 7. Phylogenies ... 6
  - Supplementary Methods 8. Selection ... 7
  - Supplementary Methods 9. Software and settings ... 7
- **Supplementary Notes** ... **8**
  - Supplementary Note 1. Tests of the three tree conflicts and earlier evidence ... 8
  - Supplementary Note 2. The earlier consensus genome ... 8
  - Supplementary Note 3. Runs of A ... 9
  - Supplementary Note 4. Initiator tRNA ... 9
  - Supplementary Note 5. Open reading frames of the other strand ... 9
  - Supplementary Note 6. Genome-length comparison ... 9
  - Supplementary Note 7. Stop codons and release factors across 25 species ... 9
  - Supplementary Note 8. Selection on mitochondrial genes across 25 species ... 11
  - Supplementary Note 9. Group I introns in *cox1/2* ... 11
- **Table S1** ... **12**
- **Table S2** ... **14**
- **Online Resource 2** ... **16**
  - Supplementary Note 10. Notes on Online Resource 2 tables ... 16
- **Fig. S1** ... **17**
- **Fig. S2** ... **18**
- **Fig. S3** ... **19**
- **Fig. S4** ... **20**
- **Fig. S5** ... **21**
- **References** ... **22**

### SUPPLEMENTARY METHODS

**Supplementary Methods 1. Strains, genomes and assemblies.** Sharma et al. (2026) described six of the seven strains; 46d2 is added here. 46a3, 46c6 and 46d2 came from undisturbed forest soil, the latter two from points 10 cm apart (Kaushik et al. 2006). F4, F5, F15 and F16 came from one fruiting body in wild elephant dung from the same forest (Sathe et al. 2010). The strains were isolated as clones, periodically sub-cloned and stored as spores in glycerol at −80 °C. We used 38 dictyostelid genome assemblies of 25 species, seven assembled here and 31 from NCBI, spanning every family (Sheikh et al. 2018; Baldauf et al. 2026). The eight complete GenBank mitochondrial genomes used as references were *D. discoideum* (NC_000895.1), *D. citrinum* (NC_007787.2), *D. intermedium* (NC_058586.1), *Heterostelium pallidum* (NC_006862.1), *H. album* (EU275726.1), *Cavenderia fasciculata* (NC_010653.1), *C. pseudoaureostipes* (OP749982.1) and *C. subdiscoidea* (OP168900.1). *Acanthamoeba castellanii* strain Neff (NC_001637.1) was the outgroup, the species used to root the mitochondrial tree. Accession numbers, BioProjects and origins are in Online Resource 2, Table 5.

We trimmed Illumina read pairs with Trimmomatic (Bolger et al. 2014) and assembled them into contigs, or continuous stretches of DNA, with MEGAHIT (Li et al. 2015). We aligned the reads with bwa-mem2 (Vasimuddin et al. 2019), polished the contigs with Polypolish in careful mode (Wick and Holt 2022; Bouras et al. 2024) and retained changes supported by Merfin (Formenti et al. 2022). We removed foreign DNA flagged by the NCBI Foreign Contamination Screen (FCS-GX, Astashyn et al. 2024). We built nuclear scaffolds with BESST (Sahlin et al. 2014) and ordered and oriented them against *D. firmibasis* with RagTag (Alonge et al. 2022). For nuclear comparisons we set aside contigs carrying mitochondrial DNA or repeats of nuclear ribosomal RNA (rRNA) genes (Online Resource 2, Table 2). We predicted nuclear genes with AUGUSTUS using the *D. firmibasis* model and miniprot protein alignments as hints (Stanke et al. 2006; Li 2023). Reads for six strains are available under NCBI BioProject PRJNA1436167 (SRR37657079 to SRR37657084, Sharma et al. 2026). The 46d2 reads are deposited under the same BioProject (SRR42293544), and all seven assemblies will be deposited there.

**Supplementary Methods 2. Annotation of the *D. giganteum* mitochondrial genomes.** We identified the mitochondrial contig in each assembly by its genes and by alignment to 46a3 with minimap2 (Li 2018). We removed one copy of the 119 bp shared by its two ends, placed the start at *nad9*, the first gene of segment A (Prommarit and Wonnapinij 2021; Prommarit et al. 2026), and aligned each circle to 46a3 with minimap2. We located protein-coding genes with miniprot, rRNA genes with blastn (Camacho et al. 2009) and transfer RNA (tRNA) genes with tRNAscan-SE in organellar mode, checked with ARAGORN (Laslett and Canbäck 2004; Chan et al. 2021). For protein-coding genes we used the universal genetic code and the eight GenBank reference genomes. miniprot places exon boundaries at the splice signals of nuclear introns, which group I introns do not use. At each group I intron in a protein-coding gene (in *D. giganteum* the two in *cox1/2*; in other dictyostelids also in *cytb* and *atp9*) we therefore moved the two exon boundaries by up to 45 nt each, keeping the reading frame and adding no stop codon, and kept the pair of boundaries that gave the highest alignment score of the whole protein against its reference protein (BLOSUM62). We set the ends of the *rnl* intron of *D. giganteum* from RNAseq reads that span the joined exons. An additional open reading frame had to start with ATG and extend for at least 200 nucleotides (nt) to a stop codon on the coding strand without being contained in an annotated protein-coding gene (Heidel and Glöckner 2008). We counted start, stop and internal TGA codons to check the genetic code (Online Resource 2, Table 1b).

The reference proteins are listed in data_tables/reference_proteins.tsv in the code release. We used existing names for open reading frames with counterparts at the same position in a GenBank genome, including *rps3.2* and *rps11.2* (*Mp27* and *Mp36* in *D. discoideum*, Bloomfield et al. 2019) and *oMp04*, *oMp05* and *oMp21* (Prommarit et al. 2025). We named other open reading frames with orf and the number of encoded amino acids (Ogawa et al. 2000). We compared opposite-strand reading frames with GenBank mitochondrial proteins of dictyostelids using blastp. We checked the two methionine tRNA genes (*trnM*) for bacterial-type initiator tRNA features (RajBhandary 1994). We searched the open reading frames for protein domains with hmmscan (Eddy 2011) and Pfam (Mistry et al. 2021). We compared reading frames of at least 80 codons inside group I introns with GenBank homing endonucleases (blastp, $E \leq 10^{-5}$, Online Resource 2, Table 10d).

In the untrimmed protein alignments with *D. discoideum* AX4, we measured the share of positions with an amino acid in both sequences that had either identical residues or a positive BLOSUM62 score (replacements more frequent than expected by chance, Henikoff and Henikoff 1992). We used Grantham distances to describe amino-acid replacements between MtvarI and MtvarII (Grantham 1974; main text, Table 2, footnote a). For coding density we assigned each base to one class so that overlapping features could not count the same base twice. Where two features overlapped, we assigned the base to the first applicable class in this order: protein-coding exon, RNA gene, additional open reading frame, intron and DNA between genes. We used the same classes for the annotated *D. discoideum* and *A. castellanii* mitochondrial genomes and the nuclear gene models (Online Resource 2, Table 1c).

**Supplementary Methods 3. Reads and RNA sequencing.** *Genomic reads.* We trimmed reads with fastp (Chen et al. 2018) and used bwa mem to select reads matching the 46a3 circle (Li and Durbin 2009). We aligned these reads and their mates to the nuclear assembly of their strain and the mitochondrial circle together with minimap2. We called differences from 46a3 with GATK Mutect2 and FilterMutectCalls in mitochondria mode (Benjamin et al. 2019; Laricchia et al. 2022). For each difference we measured the fraction of reads at that position that carried the variant. To find out whether two differences occurred on the same DNA fragment, we counted read pairs that covered both and recorded which bases they carried (Online Resource 2, Table 3d). For each of 46c6 and 46d2, we used bcftools consensus to reconstruct both variants from the calls that passed filtering, starting from the 46a3 circle (MtvarI) each time (Danecek et al. 2021). We recovered the more abundant variant with calls whose estimated fraction of supporting reads exceeded 0.5 (MtvarI in 46c6 and MtvarII in 46d2). For the other variant we used calls supported by at least 5% and at most 50% of the reads.

*RNA sequencing (RNAseq).* We aligned published reads of another *D. giganteum* strain to the 46a3 assembly with HISAT2 (Kim et al. 2019). The runs were SRR042784 and SRR042785, BioProject PRJNA48443 (BCM-HGSC 2010). We used featureCounts to measure expression as read pairs per kilobase (kb), including introns (Liao et al. 2014). We examined splicing and possible transcription start sites using read depth, the number of reads covering each base. To obtain the RNA-derived variant (MtvarIII), we counted a difference from 46a3 if at least 10 reads covered the position and at least 80% of those reads supported the alternative base. Across species we compared positions with a base in both aligned protein-coding sequences (Online Resource 2, Table 4).

**Supplementary Methods 4. Other dictyostelids and choice among gene copies.** We searched each assembly with the 34 reference mitochondrial proteins (tblastn, $E \leq 10^{-5}$), designated the contig with the most mitochondrial genes as the main contig and selected additional contigs and gene copies as described below. We excluded foreign DNA flagged by FCS-GX and annotated the remaining sequences as above. We recovered mitochondrial genomes from 31 of the 38 assemblies (20 species). We used complete GenBank genomes for *C. fasciculata*, *H. album* and *D. intermedium*, whose assemblies held mitochondrial DNA in pieces. We excluded the other four assemblies, which each held at most four mitochondrial genes, and added the GenBank genomes of *C. pseudoaureostipes* and

*C. subdiscoidea*, for a total of 36 dictyostelid mitochondrial genomes from 25 species (Online Resource 2, Table 5). We determined segment order from contigs spanning junctions and compared gene order within segments with that of *D. giganteum* (Prommarit et al. 2025, Online Resource 2, Table 7). We located group I introns, a class of self-splicing introns, in gaps in alignments to the mitochondrial DNA (miniprot for *cox1/2*, *cytb* and *atp9* proteins, blastn for GenBank *rnl* sequences). We searched nuclear assemblies for NUMTs and required their contigs to carry at least 2 kb of DNA assigned to slime moulds by FCS-GX outside the candidate regions (Supplementary Methods 5).

Additional contigs had to be at most 100 kb long and have mitochondrial protein matches covering at least 20% of the contig. The median amino-acid identity of those matches had to be within 20 percentage points of the main contig’s median or higher. These thresholds excluded nuclear contigs with short NUMTs and weak protein matches.

We grouped copies into distinct types if they differed at more than 1% of compared DNA positions. We typed the genes of 32 assemblies (21 species), including the 31 with mitochondrial genomes used in the panel and *D. intermedium*. We first excluded contigs flagged EXCLUDE by FCS-GX. If a gene had several types, we also excluded those on contigs FCS-GX did not assign to slime moulds. We used a gene directly if only one type remained, or used the type on the main mitochondrial contig if it identified a single type. Otherwise we ruled out a type if it was at least 99% identical at aligned positions to the corresponding gene of another species and the median identity of single-type genes shared by the two genomes was below 97%. We omitted genes without one qualifying type and fragments that could not be aligned. Online Resource 2, Table 6 gives the count by rule.

We searched every nuclear assembly for genes encoding the release factors RF1 and RF2 with miniprot (Li 2023), using the RF1-type and RF2-type proteins of *D. giganteum* 46a3 as queries. We retained predicted proteins that contained the Pfam PCRF and RF-1 domains (hmmsearch, $E \leq 10^{-5}$). We assigned them to RF1 or RF2 based on the stop codon recognition motif, with PxT identifying RF1 and SPF identifying RF2 (Ito et al. 2000).

*Transfer of intron 1.* We aligned the copies of intron 1 (*cox1/2* site 111–113) of the four species that carry it, one genome per species, with MAFFT (--auto; Katoh and Standley 2013) and built a maximum likelihood tree with IQ-TREE 2 (Minh et al. 2020) under the model chosen by ModelFinder (TPM3+F+G4; Kalyaanamoorthy et al. 2017), with 1,000 ultrafast bootstrap replicates (Hoang et al. 2018).

**Supplementary Methods 5. Search for NUMTs.** We searched for NUMTs in the 34 genomes with nuclear assemblies (23 species).

(1) *Finding candidates.* We searched each assembly with its own mitochondrial genome after excluding its mitochondrial contigs. We used blastn in dc-megablast mode with $E \leq 10^{-10}$ and low-complexity filtering on, merging matches less than 1 kb apart. To find more divergent copies, we also used tblastn with the mitochondrial proteins and $E \leq 10^{-5}$, merging matches to the same gene that were less than 3 kb apart.

(2) *Contaminants.* We removed candidates in ranges that FCS-GX flagged for exclusion, trimming or correction. We also removed stretches whose blastn bit score against bacterial DNA was at least 0.8 times their bit score against mitochondrial DNA.

(3) *Nuclear genes.* We used blastp to compare the amino-acid sequences translated from the candidate nuclear DNA stretches found by tblastn. We discarded a match if its best match was a nuclear protein of *D. discoideum* AX4 or *H. album*, a bacterial protein or another mitochondrial gene, or if it had no match.

(4) *Mitochondrial fragments.* We excluded stretches flanked on both sides by less than 1 kb of other DNA. If the stretch reached one end of its contig, we kept it at this step only if at least 1 kb of flanking DNA lay on the other side of the stretch. We then required at least 2,000 bp of sequence outside all candidate stretches that FCS-GX assigns to slime moulds, supporting its placement in nuclear DNA.

Of the 47 protein matches kept after step 3, 45 lie within confirmed NUMTs. The two matches outside the NUMTs were found only by the protein search and were excluded from the NUMT count. Each spans 32% of mitochondrial *rps12* of *D. discoideum* AX4. At the aligned residues their amino-acid identities are 70.0% in CR116C and 73.7% in OT3A. Online Resource 2, Table 9 gives the counts at each step.

**Supplementary Methods 6. Mitochondrial against nuclear differences.** We aligned nuclear DNA within each species with the PGGB pangenome graph (Garrison et al. 2024) and between species with Progressive Cactus (Armstrong et al. 2020). For mitochondrial DNA we used lastz to align each selected mitochondrial contig of one strain or species to every selected mitochondrial contig of the other (Harris 2007). We counted single-base substitutions per position aligned in all genomes in the comparison and divided the mitochondrial value by the nuclear value. A ratio of 1 indicates equal divergence per site. We counted coding positions separately. For *D. giganteum* the mitochondrial value for each pair reflects the chance of drawing different variants from its two strains, estimated from the MtvarII read shares. We also compared the nuclear small-subunit (18S) rRNA genes.

The three within-species comparisons used seven *D. giganteum* strains, three *D. discoideum* strains (AX4, CR116C, OT3A) and three *D. citrinum* strains (OH494, Cf3b, GS8b). The between-species pairs are listed in Online Resource 2, Table 12.

(1) *Genomes.* We ran FCS-GX in screen mode with each species’ taxonomy identifier. We excluded ranges or contigs flagged for exclusion, trimming or correction. The screen flagged nothing in six of the eleven assemblies screened (seven species). It removed the largest shares of assembled bases in *D. gargantuum* (20.3721%) and *D. capitatum* (17.7176%), mostly bacterial and fungal DNA (Online Resource 2, Table 12c). We excluded mitochondrial contigs from the nuclear count.

(2) *Within species.* In each PGGB graph we used a segment length and block length of 2,000 bp, at least 95% identity over aligned bases, $k = 23$ and contigs of at least 1,000 bp (-s 2000 -l 2000 -p 95 -k 23). The references were 46a3, AX4 and Cf3b, respectively. We read substitutions with two alleles from the graph using vg deconstruct (Garrison et al. 2018). If a strain lacked a call at a site, we took its base from the strain’s own alignment to the reference (minimap2, asm5 mode) and retained the site only if the base matched one of the two alleles. We excluded insertions, deletions and changes of several bases.

(3) *Between species.* For Progressive Cactus we used a guide tree with a branch length of 0.02 for each genome, except 0.01958 and 0.02095 for *D. giganteum* and *D. gargantuum*, respectively. We read the alignments with hal2maf (Hickey et al. 2013). We kept only orthologous blocks, which align corresponding genomic regions, with mapping quality at least 5. We counted single-base substitutions whose neighbours were aligned and equal in the two genomes.

(4) *Mitochondrial DNA.* Each set contained the main mitochondrial contig and contigs that added sequence from the same copy. The latter either overlapped the main contig at 99% identity or more or carried a gene copy used in the trees (Supplementary Methods 4). We excluded contigs with nuclear-type DNA at one end and contigs whose alignment to the set covered at least 25% of their length (at least 200 bp) at below 99% identity. We aligned each mitochondrial contig in one genome’s set to each mitochondrial contig in the comparison genome’s set on both strands with lastz (default HOXD70 scoring, --step=1, --ambiguous=iupac). Lastz scores the full length of each local alignment by its matches, mismatches and gaps. For each reference base, we took the first alignment with the highest score among alignments that also had a top score for the matching base in the comparison genome. This reciprocal rule reduces matches to weaker copies of a sequence. We counted mismatches with matching columns on both sides, or at the end of a block, as single-base substitutions.

(5) *Positions excluded.* In both genomes we excluded ambiguous bases (N) and runs of five or more identical bases.

(6) *Coding DNA.* We used coding sequences from the 46a3 and *D. brefeldianum* AUGUSTUS models, NCBI RefSeq models for *D. discoideum* AX4, and NCBI annotations for *D. citrinum* Cf3b and *D. firmibasis* TNS-C-14. For the mitochondrial genome we used the 34 protein-coding genes without their introns. All remaining positions counted as non-coding.

(7) *Expected differences in D. giganteum.* Let $p_s$ be the mean fraction of reads carrying MtvarII across its 13 substitutions in strain s. It is 0.4364 in 46c6, 0.7823 in 46d2 and 0 in the other five strains. Two independently drawn genomes differ at the 13 sites only when one is MtvarI and the other is MtvarII. For strains A and B the expected count is $13\,[p_A(1 - p_B) + p_B(1 - p_A)]$. For example, 46a3 carries only MtvarI, so the expected count for 46c6 and 46a3 is $13 \times 0.4364 = 5.67$ substitutions. For each pair we divided the expected count by the 45,157 positions compared to obtain differences per site. All 13 substitutions fall within these positions (Table S2).

We located the nuclear small-subunit ribosomal RNA (18S rRNA) genes in the nuclear assemblies and in separate contigs carrying ribosomal RNA genes with barrnap (eukaryote models, Seemann 2018) and with blastn against the *D. giganteum* WS589 reference (GenBank AM168042.1, Schaap et al. 2006). We aligned the seven complete genes with MAFFT in automatic mode and compared individual positions.

**Supplementary Methods 7. Phylogenies.** We used the proteins of 34 mitochondrial genes and 219 nuclear genes from Benchmarking Universal Single-Copy Orthologs (BUSCO, Tegenfeldt et al. 2025). We aligned each gene with MAFFT (Katoh and Standley 2013), trimmed positions with trimAl (Capella-Gutiérrez et al. 2009), combined the alignments and inferred maximum-likelihood trees with IQ-TREE 2 (Minh et al. 2020). We measured support by resampling alignment positions in 1,000 ultrafast bootstrap replicates (Hoang et al. 2018). For the mitochondrial tree we also used 1,000 replicates of the SH-like approximate likelihood-ratio test (SH-aLRT) to assess how much each branch improves the fit (Guindon et al. 2010). We compared the 34 genomes (23 species) shared by the trees. We used the approximately unbiased (AU) test to compare the best mitochondrial tree with trees forced to contain each conflicting nuclear grouping (Shimodaira 2002). We checked the effect of amino-acid composition using Dayhoff-6 recoding (Susko and Roger 2007, Supplementary Note 1).

We aligned mitochondrial proteins with MAFFT L-INS-i and nuclear proteins with MAFFT in automatic mode. We trimmed both with trimAl in automated1 mode. We rooted the mitochondrial tree on *A. castellanii*. Each gene initially formed a partition that could have its own model of amino-acid change (Chernomor et al. 2016).

ModelFinder (Kalyaanamoorthy et al. 2017) merged partitions using relaxed clustering of the top 10% of candidate partition pairs (Lanfear et al. 2014) and selected models by Bayesian information criterion (BIC).

Model selection gave six partitions (Online Resource 2, Table 11). LG+F+R4 was selected for two partitions (*atp1*, *atp6*, *cox1/2*, *cox3*, *cytb*, *nad1*, *nad3* and, in the second partition, *atp8*, *nad11*, *nad2*, *nad4*, *nad4L*, *nad9*, *rpl11*, *rpl14*, *rpl16*, *rpl2*, *rps12*, *rps14*, *rps19*). LG+F+I+G4 was selected for *atp4*, *nad6*, *rpl5*, *rpl6*, *rps11*, *rps13*, *rps2*, *rps3*, *rps4* and *rps8*. LG+I+G4 was selected for *atp9* and *nad7*, cpREV+F+R4 for *nad5*, and LG+G4 for *rps7*. In this notation LG and cpREV are empirical amino-acid replacement matrices (Adachi et al. 2000; Le and Gascuel 2008), +F means that the amino-acid frequencies were taken from the data, +I allows a proportion of invariable sites, +G4 lets rates vary among sites according to a gamma distribution with four categories (Yang 1994), and +R4 lets them vary with four free rate categories (Soubrier et al. 2012).

For the nuclear tree we used BUSCO genes complete and in a single copy in at least 35 of the 38 assemblies (25 species). BIC selected one model (LG+F+I+G4) for the combined alignment.

For the approximately unbiased (AU) tests we used 10,000 RELL replicates, resampling site log likelihoods (Online Resource 2, Table 11f). For Dayhoff-6 recoding we grouped amino acids as AGPST, DENQ, HKR, ILMV, FWY and C. BIC selected MK+FQ+R5, and we used 1,000 ultrafast bootstrap replicates.

**Supplementary Methods 8. Selection.** We used HyPhy to estimate one ratio of amino-acid-changing to silent substitution rates (dN/dS) per mitochondrial protein-coding gene over the tree of all 25 species, one genome per species (Kosakovsky Pond and Frost 2005; Kosakovsky Pond et al. 2020; Online Resource 2, Table 8).

We fitted the MG94×REV codon model with HyPhy's fixed effects likelihood (FEL) method to estimate dN/dS. Strains of one species share most of their evolutionary history, so their genes are not independent observations, and including several strains would give that species more weight than the others. We therefore used one genome for each of the 25 species. Twenty-one of them are represented in the panel by a single genome; for the other four we chose as follows. For *D. discoideum* and *D. citrinum* we took the one genome complete on one contig: AX4 (also the reference genome) and OH494, respectively. All seven *D. giganteum* genomes are complete; we took 46a3, which carries MtvarI, the variant of five of the seven strains. *D. cf. discoideum* has no genome complete on one contig; of its two genomes we took M4B, which gives complete coding sequences for more of the genes (23 of the 34, against 19 for S6B). Gene copies were chosen by the rules in Supplementary Methods 4. Where a reading frame was broken, we included only complete codons aligned to amino acids of the reference protein.

**Supplementary Methods 9. Software and settings.** The software used was ARAGORN 1.2.38, AUGUSTUS 3.5.0, barrnap 0.9, BESST 2.2.8, BLAST+ 2.12.0, BUSCO 6.0.0, bwa 0.7.17 (0.7.19 for scaffolding), bwa-mem2 2.2.1 (polishing), fastp 0.20.1, FCS-GX 0.5.5 (database of 24 January 2023), featureCounts 2.0.2, GATK 4.5.0.0, HAL 2.2 (hal2maf, as distributed with Progressive Cactus), HISAT2 2.2.1, HMMER 3.3.2 (with the profiles of Pfam 38.0), HyPhy 2.5.36, IQ-TREE 2.0.7, lastz 1.04.52, MAFFT 7.490, MEGAHIT 1.2.9, Merfin 1.1, minimap2 2.22 (2.31 for Supplementary Methods 6), miniprot 0.18 (0.13 for the gene-prediction hints), PGGB 0.7.2 (with wfmash 0.14.0, seqwish 0.7.11, smoothxg 0.8.2, odgi 0.9.2 and vg 1.63.1), Polypolish 0.6.0, Progressive Cactus 3.2.1, RagTag 2.1.0, RepeatMasker 4.2.3 and RepeatModeler 2.0.8, samtools and bcftools 1.13 (samtools 1.25 for scaffolding), Trimmomatic 0.40, trimAl 1.5 and tRNAscan-SE 2.0.12.

*Assembly and annotation settings.* Trimmomatic removed adapters, trimmed ends below base quality 3, cut reads where the mean quality in a four-base window fell below 15 and discarded reads shorter than 36 bases. MEGAHIT used stretches of k bases (k-mers) with k from 21 to 141 in steps of 10. Polypolish used uniquely aligned reads. It changed a base if at least 5 reads and 80% or more of the reads covering the site supported the new base and fewer than 10% of those reads supported the old one. Merfin retained changes that improved agreement with read 21-mers. FCS-GX used taxonomy identifier 5787 (*D. giganteum*). We discarded contigs under 500 bp. BESST used each strain’s own read pairs and RagTag used the *D. firmibasis* assembly GCA_036169595.1. We masked repeats before gene prediction, using a *D. giganteum* library of 35 repeat families. The AUGUSTUS hints came from miniprot alignments of proteins from *D. firmibasis*, *D. discoideum* and *Porphyrostelium purpureum*.

*Genomic read settings.* Fastp removed adapters, poly-G stretches and low-quality ends with paired-read adapter detection and a minimum read length of 50 bases. Mutect2 used primary alignments to the mitochondrial circle, with minimum mapping quality 20 and base quality 10. At positions without a variant call, we used read depth at the same thresholds. We counted each read pair once per test, for differences 14 and 15 and for differences 10 and 11. We classified pairs as carrying MtvarI at both positions, MtvarII at both positions, or one base from each variant.

*RNAseq settings.* The two runs came from one library selected for RNA with poly(A) tails and sequenced at 75 bases per read. We counted each pair once and left pairs unassigned if they mapped to more than one site or overlapped two genes. We summed read depths from both runs with samtools depth (Danecek et al. 2021). For MtvarIII we required mapping quality and base quality of at least 20. The between-species comparisons used the dN/dS codon alignments, with 33 genes in *D. gargantuum* and 34 in *D. discoideum* (Online Resource 2, Table 4).

#### SUPPLEMENTARY NOTES

**Supplementary Note 1. Tests of the three tree conflicts and earlier evidence.** The IQ-TREE chi-square test identified 11 of the 37 sequences as differing in amino-acid composition from the average ($p < 0.05$). The substitution models assume shared amino-acid frequencies across lineages. The main text reports support after Dayhoff recoding (Online Resource 2, Table 11g).

The nuclear placement of *Rostrostelium* (conflict B) agrees with the nuclear phylogenies of Schilde et al. (2019) and Baldauf et al. (2026), and the mitochondrial placement of *Synstelium* with the mitochondrial *rns* tree of Prommarit et al. (2025). In the nuclear analysis of Baldauf et al. (2026), 35.5% of the genes strongly support placing *Rostrostelium ellipticum* with other genera. A conflict between mitochondrial protein trees and rRNA trees of dictyostelids was reported before by Prommarit et al. (2025), at a node with 26% bootstrap support.

**Supplementary Note 2. The earlier consensus genome.** The consensus mitochondrial genome of Sharma et al. (2026, CM184272.1) is the 46a3 mitochondrial contig. Its 50,452 bp include 119 bp repeated at the two ends. Removing one copy of the overlap gives the 50,333-bp circle. Sharma et al. (2026) identified protein-coding genes by open reading frame prediction and similarity searches (Materials and Methods, p. 8). The GenBank record labels its 20 coding sequences “hypothetical protein”, so it does not identify which predictions make up the 36 genes reported in the paper. We matched known mitochondrial proteins gene by gene and counted the 34 conserved protein-coding genes separately from the 10 additional open reading frames. The different length comes from the repeated ends of the contig, and the different gene counts reflect the annotation methods applied to the same sequence. Sharma et al. (2026) predicted 16 tRNA genes for 14 amino acids with tRNAscan-SE 2.0.12 (p. 8). They did not use organellar mode. We used organellar mode and checked the predictions with ARAGORN, identifying 17 tRNA genes for 15 amino acids.

**Supplementary Note 3. Runs of A.** At difference 14, MtvarI has eight A’s and MtvarII has nine. In 46c6 and 46d2 the extra A is supported by 43.8% and 78.5% of the reads covering difference 14, respectively, consistent with the shares at the other MtvarII differences (Fig. 2b). In F4, the reads show one A more or one A fewer in long runs more often than those of the other strains. In *rpl5*, 51 of 918 reads (5.6%) carry one A more and 67 of 918 (7.3%) carry one A fewer than the MtvarI sequence. In *rpl2*, where the F4 assembly has the usual 14 A’s, 72 of 1,019 reads (7.1%) carry one A more and 115 of 1,019 (11.3%) carry one A fewer (Online Resource 2, Table 3).

Two assemblies carry one extra A in a long run of A's within a gene, F4 in *rpl5* and 46d2 in *rpl2*; read as assembled, it would shift the reading frame of the gene. Only 1.4% to 7.1% of the reads of any strain carry it, so we treat it as an error of sequencing or assembly, and assume that the mt genome of strain F4 is also MtvarI. We removed the extra A from the sequences of F4 and 46d2 deposited in GenBank.

**Supplementary Note 4. Initiator tRNA.** Initiator tRNA delivers the first amino acid when a protein is made. Of the two *trnM* genes, *trnM1* (between *rns* and *nad1*) has two structural features associated with bacterial-type initiator tRNA: three G:C pairs at the base of the anticodon stem and an A11:U24 pair in the D stem (RajBhandary 1994). Both *trnM* genes have G1:C72 at the top of the acceptor stem, where bacterial-type initiators usually have an unpaired 1:72 position. *trnM2* (between *atp9* and *nad9*) has none of the three features and may deliver methionine during elongation, after translation has begun (Fig. S1). Every *Dictyostelium* and *Cavenderia* mitochondrial genome complete on one contig likewise has one *trnM* with the two anticodon-stem and D-stem features, always between *rns* and *nad1*, and another with at most one of them (Online Resource 2, Table 7e). The inferred roles are structural predictions.

**Supplementary Note 5. Open reading frames of the other strand.** We tested whether the open reading frames on the opposite strand of *D. giganteum* can arise from codon use on the coding strand. For each of the 33 intron-free protein-coding genes, we shuffled the codons 1,000 times while keeping the same codons within each gene. The median after shuffling was 6 opposite-strand open reading frames of at least 200 nt, with the central 95% of simulated counts ranging from 2 to 11. The same genes had 7 observed opposite-strand open reading frames (Online Resource 2, Table 10).

For *Mp36*, the long, divergent *D. discoideum* counterpart of *rps11.2*, Bloomfield et al. (2019, SI Appendix Fig. S8B) inferred descent from the ancestral mitochondrial ribosomal protein S11 gene from the similarity at its C terminus and its position in the genome.

**Supplementary Note 6. Genome-length comparison.** The nine GenBank mitochondrial genomes are *Heterostelium pallidum* (47,653 bp), *H. album* (48,042 bp), *Cavenderia fasciculata* (54,563 bp), *D. discoideum* AX4 (55,564 bp), *D. citrinum* (57,820 bp), *D. intermedium* (58,627 bp), *C. subdiscoidea* (58,831 bp), *Dictyostelium* sp. TH18CC (64,936 bp, OP168901.1) and *C. pseudoaureostipes* (68,470 bp). The six further assembly contigs are from *Rostrostelium ellipticum* (49,023 bp), *D. firmibasis* TNS-C-14 (54,564 bp), *H. multicystogenum* (55,784 bp), *D. capitatum* (59,766 bp), *D. citrinum* OH494 (61,224 bp) and *Synstelium polycarpum* (66,720 bp). Two GenBank genomes (*H. pallidum* and *H. album*) and one draft contig (*R. ellipticum*) are shorter than the 50,333-bp MtvarI circle. The *H. multicystogenum* sequence is also shorter (43,609 bp) after removal of its terminal overlap.

**Supplementary Note 7. Stop codons and release factors across 25 species.** In one genome of each of the 25 species, chosen as for dN/dS (Supplementary Methods 8), 617 of the 704 complete protein-coding genes end in TAA, 58 in TAG and 29 in TGA (Online Resource 2, Table 5c). TGA is used in 17 species, by at most three genes per genome, mostly *rpl16* (9 species), *rps2* (7) and *rps3* (6); eight species, including three of the four *Cavenderia* species, do not use it.

Heidel and Glöckner (2008) saw a TAA shortly after each TGA stop in *D. discoideum*, *D. citrinum* and *H. album* PN500. They suggested that dictyostelids might be starting to read TGA as tryptophan through an ambiguous intermediate (Schultz and Yarus 1994), in which a mutant tryptophan tRNA reads TGA in some rounds of translation while the release factor still ends translation there in others; the second stop would then end the occasional longer protein. Across the 25 species, another in-frame stop follows within two codons after 18 of the 29 TGA stops, against 153 of the 675 TAA and TAG stops (one-sided Fisher's exact test, $p = 1.1 \times 10^{-5}$). However, 23 of the 29 TGA stops overlap the ATG of the next gene or reading frame (ATGA), which is read in a frame shifted by one base. Only TGA allows this overlap; 54 TAA stops instead share their last A with the next ATG (TAATG). Of the 18 TGA stops followed within two codons by another stop, 15 are such overlaps, so the second stop lies within the next gene but not in its frame; the other three lie at the ends of short contigs, where the next gene is incomplete. Only two TGA stops, those of *nad4* in *D. intermedium* PJ-11 and *rps3* in *D.* cf. *discoideum* M4B, are not followed by a gene. The gene arrangement therefore explains the second stops as well as read-through does. Read-through would add only tryptophan in 11 of the 18 cases (TGA followed by TAA or TAG), tryptophan and isoleucine in 4 (TGA ATT TAA), tryptophan and lysine in 2 (TGA AAA TAA) and tryptophan and valine in 1 (TGA GTT TAA). Iwamoto et al. (1998) described these overlaps in *D. discoideum*, and the same ribosomal protein genes overlap in the mitochondria of *Tsukubamonas globosa* (Kamikawa et al. 2014). In bacteria, overlaps of one and four nucleotides between neighbouring genes are common; the ribosome that finishes the first gene can start the second at the overlapping start codon without leaving the mRNA, and such pairs often encode subunits of the same protein complex (Huber et al. 2023). In such an overlap, changing TGA to TAA or TAG would destroy the next gene's ATG, which may explain why TGA persists in a few genes of these A+T-rich genomes.

In the mitochondria of all animals and fungi, and of some other organisms, TGA codes for tryptophan (Knight et al. 2001). Two models explain how a stop codon comes to specify an amino acid. In the codon capture model, the codon first disappears from the genes and its release factor can then be lost; the codon later reappears and is read by a variant tRNA whose anticodon pairs with it (Osawa and Jukes 1989). In the ambiguous intermediate model, TGA is read exclusively as an amino acid only after the loss of release factor 2 (RF2), the sole release factor for this codon (Schultz and Yarus 1994; Duarte et al. 2012). A gene for release factor 1 (RF1), which ends translation at TAA and TAG, was found in all 38 nuclear assemblies, and a gene for RF2, which ends translation at TAA and TGA (Ito et al. 2000), in 36 assemblies representing 24 of the 25 species with a nuclear assembly (Online Resource 2, Table 5d). No RF2-type gene was detected in the *D. citrinum* OH494 assembly (the other two *D. citrinum* assemblies contain it) or in the single assembly of *H. multicystogenum*. Heidel and Glöckner (2008) placed *C. fasciculata*, which uses no TGA and retains RF2, at the first step of codon capture. Of the eight species with no TGA stop codons, six have a nuclear assembly (*Acytostelium leptosomum*, *C. fasciculata*, *Coremiostelium polycephalum*, *D. dimigraforme*, *D. rosarium* and *Polysphondylium violaceum*), and all six likewise retain genes for both RF1 and RF2. Codon capture predicts that loss of the codon precedes loss of the release factor, the order Duarte et al. (2012) found across eukaryotes.

In *H. pallidum*, the TGA stops of *rps3*, *rps8* and *rpl16* overlap the ATG of the next gene (*rpl16*, *rpl6* and *rpl14*), as in *H. album*, where the same genes end in TAATG or ATGA. The GenBank record of *H. pallidum* CK8 (NC_006862), deposited without an accompanying publication, reads TGA as tryptophan (translation table 4), so its models of these three genes read through the TGA into the next gene, in another reading frame, and end at a stop codon after a further 13, 7 and 0 codons (in *rpl16* the stop codon directly follows the TGA); Prommarit et al. (2025) followed this record. The TGA codons of *H. pallidum* are therefore more simply explained as stop codons, and no dictyostelid has been shown to read TGA as tryptophan. These observations fit the first step of codon capture but do not show that the code is changing.

**Supplementary Note 8. Selection on mitochondrial genes across 25 species.** Heidel and Glöckner (2008) estimated the ratio of amino-acid-changing to silent substitution rates (dN/dS) for individual mitochondrial genes of four dictyostelid species. They found the highest value for *atp8* and ranked the ribosomal protein genes between the ATP synthase genes and the cytochrome oxidase and NADH dehydrogenase genes. Prommarit et al. (2025) estimated dN/dS for groups of genes across eight species. Across the 25 species of this study, one genome per species (Fig. S3; Supplementary Methods 8), dN/dS is far below 1 for every gene. Values range from 0.0166 (*nad7*) to 0.1288 (*rps11*), with a median of 0.0552 over the 34 protein-coding genes. The highest values are for *rps11* (0.1288) and *rps3* (0.1147), both of which encode proteins of the small ribosomal subunit, and of the five gene groups the ten *rps* genes have the highest median (0.074); *atp8* ranks seventh (0.0815). Mammalian mitochondria do not encode proteins of the small ribosomal subunit. Among the genes that they do encode (*nad1* to *nad6*, *nad4L*, *cytb*, *cox1/2*, *cox3*, *atp6* and *atp8*), *atp8* has the highest dN/dS, as it has the highest rate of amino-acid-changing substitutions in mammals (Pesole et al. 1999). The ranking found across four species therefore does not hold when more species are compared: among the proteins encoded by dictyostelid mitochondrial genes, those of the small ribosomal subunit are the least constrained.

**Supplementary Note 9. Group I introns in *cox1/2*.** Group I introns interrupt *cox1/2* at nine sites in 15 of the 25 species; a site is a position in the *D. discoideum* AX4 protein, and an intron within three residues of the next one is counted at the same site (Online Resource 2, Table 10e). Intron 1 of *D. giganteum* lies at a site occupied by an intron in only three other species, *D. firmibasis*, *Cavenderia fasciculata* and *C. pseudoaureostipes*, which lie far apart on the mitochondrial tree. Intron 2 lies at a site occupied only within the genus *Dictyostelium*, in *D. giganteum* and seven other species (*D.* cf. *discoideum*, *D. citrinum*, *D. dimigraforme*, *D. discoideum*, *D. firmibasis*, *D. gargantuum* and *D. intermedium*). The site is empty in *D. brefeldianum*, *D. capitatum* and *D. rosarium*, which fits a single gain followed by one loss in their lineage. Only *D. giganteum* and *D. firmibasis* carry both introns.

The homing endonuclease encoded in a group I intron cleaves a target site 14 to 40 bp long in copies of the host gene that lack the intron, and so starts the transfer of the intron into them (Stoddard 2005). Introns are lost mostly by retroprocessing, in which an intron-free DNA copy of the spliced mRNA replaces the gene, and less often by precise deletion (Mukhopadhyay and Hausner 2021). The scattered distribution of intron 1 therefore reflects repeated loss, transfer between lineages, or both. Heidel and Glöckner (2008) found no sign of transfer among the four dictyostelids they compared, because the trees of the introns and of their endonucleases agreed with the species tree. By the same criterion, intron 1 shows no sign of transfer: in a maximum likelihood tree of its four copies (Supplementary Methods 4), the copy of *D. giganteum* groups with that of *D. firmibasis* (bootstrap support 100%) and the two *Cavenderia* copies with each other, as in the mitochondrial tree. A single transfer into the common ancestor of *D. giganteum* and *D. firmibasis* would, however, give the same tree, so such a transfer cannot be distinguished from repeated loss.

**Table S1. Genes and open reading frames of MtvarI** (the 46a3 circle, 50,333 bp). Positions are numbered from the first base of *nad9*. The two features between segments are assigned to the segments they follow (*trnM2* to B and *orf215* to C). The dagger marks genes with introns. *cox1/2* has two group I introns (1,220 and 1,378 bp), each with a homing-endonuclease reading frame. *rnl* has a 356-bp group I intron without one. The lengths in the table include introns. The ends of *rnl* and of the 5S rRNA gene are approximate. Amino-acid counts exclude stop codons.

| Gene | Product | Position | Length (bp) | Segment | Amino acids | Start / stop |
|---|---|---|---|---|---|---|
| *nad9* | NADH dehydrogenase subunit 9 | 1–630 | 630 | A | 209 | ATG / TAA |
| *nad7* | NADH dehydrogenase subunit 7 | 633–1,853 | 1,221 | A | 406 | ATG / TAA |
| *orf159* | hypothetical protein | 1,858–2,337 | 480 | A | 159 | ATG / TAA |
| *atp6* | ATP synthase subunit 6 | 2,344–3,078 | 735 | A | 244 | ATG / TAA |
| *trnY* | tRNA-Tyr (anticodon GUA) | 3,102–3,183 | 82 | A | | |
| *rpl11* | ribosomal protein L11 | 3,317–3,823 | 507 | A | 168 | ATG / TAA |
| *oMp21* | hypothetical protein (*Mp21*-like) | 3,829–4,368 | 540 | A | 179 | ATG / TAA |
| *rps12* | ribosomal protein S12 | 4,340–4,756 | 417 | A | 138 | ATG / TAA |
| *rps7* | ribosomal protein S7 | 4,757–5,245 | 489 | A | 162 | ATG / TAA |
| *rpl2* | ribosomal protein L2 | 5,236–6,036 | 801 | A | 266 | ATG / TAG |
| *rps19* | ribosomal protein S19 | 6,029–6,292 | 264 | A | 87 | ATG / TAA |
| *rps3* | ribosomal protein S3 | 6,292–7,611 | 1,320 | A | 439 | ATG / TGA |
| *rps3.2* | ribosomal protein S3, second part (*Mp27*-like) | 7,608–11,198 | 3,591 | A | 1,196 | ATG / TAA |
| *rpl16* | ribosomal protein L16 | 11,205–11,633 | 429 | A | 142 | ATG / TAA |
| *rpl14* | ribosomal protein L14 | 11,637–12,017 | 381 | A | 126 | ATG / TAA |
| *rpl5* | ribosomal protein L5 | 12,017–12,577 | 561 | A | 186 | ATG / TAA |
| *rps14* | ribosomal protein S14 | 12,577–12,882 | 306 | A | 101 | ATG / TAA |
| *rps8* | ribosomal protein S8 | 12,882–13,328 | 447 | A | 148 | ATG / TAA |
| *rpl6* | ribosomal protein L6 | 13,329–13,841 | 513 | A | 170 | ATG / TAA |
| *rps13* | ribosomal protein S13 | 13,844–14,353 | 510 | A | 169 | ATG / TAG |
| *rps11* | ribosomal protein S11 | 14,335–14,721 | 387 | A | 128 | ATG / TAA |
| *rps11.2* | divergent *rps11*-like open reading frame (*Mp36*-like) | 14,723–17,059 | 2,337 | A | 778 | ATG / TAA |
| *trnI* | tRNA-Ile (anticodon GAU) | 17,089–17,162 | 74 | A | | |
| *trnH* | tRNA-His (anticodon GUG) | 17,169–17,241 | 73 | A | | |
| *nad11* | NADH dehydrogenase subunit 11 | 17,273–19,336 | 2,064 | A | 687 | ATG / TAG |
| *nad5* | NADH dehydrogenase subunit 5 | 19,327–21,336 | 2,010 | A | 669 | ATG / TAA |
| *trnF* | tRNA-Phe (anticodon GAA) | 21,395–21,467 | 73 | A | | |
| *rps4* | ribosomal protein S4 | 21,502–22,311 | 810 | A | 269 | ATG / TAA |
| *trnL1* | tRNA-Leu (anticodon UAA) | 22,326–22,409 | 84 | A | | |
| *rps2* | ribosomal protein S2 | 22,436–23,305 | 870 | A | 289 | ATG / TAA |
| *nad4L* | NADH dehydrogenase subunit 4L | 23,306–23,602 | 297 | A | 98 | ATG / TAA |
| *trnL2* | tRNA-Leu (anticodon UAG) | 23,616–23,698 | 83 | A | | |
| *trnA* | tRNA-Ala (anticodon UGC) | 23,720–23,793 | 74 | A | | |
| *trnE* | tRNA-Glu (anticodon UUC) | 23,817–23,888 | 72 | A | | |
| *nad4* | NADH dehydrogenase subunit 4 | 23,925–25,574 | 1,650 | A | 549 | ATG / TAA |
| *nad2* | NADH dehydrogenase subunit 2 | 25,577–27,055 | 1,479 | A | 492 | ATG / TAA |
| *oMp04* | hypothetical protein (*Mp04*-like) | 27,057–27,290 | 234 | A | 77 | ATG / TGA |
| *cox3* | cytochrome c oxidase subunit 3 | 27,287–28,564 | 1,278 | A | 425 | ATG / TAA |
| *oMp05* | hypothetical protein (*Mp05*-like) | 28,583–29,851 | 1,269 | A | 422 | ATG / TAA |
| *cox1/2*† | cytochrome c oxidase subunits 1 and 2 | 29,859–34,748 | 4,890 | A | 763 | ATG / TAA |
| *orf160* | hypothetical protein | 34,766–35,248 | 483 | A | 160 | ATG / TAA |
| *orf169* | hypothetical protein | 35,255–35,764 | 510 | A | 169 | ATG / TAA |
| *atp1* | ATP synthase subunit 1 | 35,859–37,418 | 1,560 | A | 519 | ATG / TAA |
| *rnl*† | large-subunit ribosomal RNA | 37,690–40,850 | 3,161 | C | | |
| 5S rRNA | 5S ribosomal RNA | 40,898–41,006 | 109 | C | | |
| *trnQ* | tRNA-Gln (anticodon UUG) | 41,027–41,099 | 73 | C | | |
| *trnW* | tRNA-Trp (anticodon CCA) | 41,180–41,250 | 71 | C | | |
| *cytb* | cytochrome b | 41,547–42,713 | 1,167 | C | 388 | ATG / TAA |
| *atp8* | ATP synthase subunit 8 | 42,715–43,047 | 333 | C | 110 | ATG / TAA |
| *atp4* | ATP synthase subunit 4 | 43,047–43,538 | 492 | C | 163 | ATG / TAG |
| *nad3* | NADH dehydrogenase subunit 3 | 43,532–43,894 | 363 | C | 120 | ATG / TAA |
| *orf215* | hypothetical protein | 44,076–44,723 | 648 | C | 215 | ATG / TAA |
| *trnC* | tRNA-Cys (anticodon GCA) | 44,983–45,054 | 72 | B | | |
| *trnN* | tRNA-Asn (anticodon GUU) | 45,068–45,140 | 73 | B | | |
| *rns* | small-subunit ribosomal RNA | 45,309–46,845 | 1,537 | B | | |
| *trnM1* | tRNA-Met (anticodon CAU) | 46,866–46,936 | 71 | B | | |

| **Gene** | **Product** | **Position** | **Length (bp)** | **Segment** | **Amino acids** | **Start / stop** |
| --- | --- | --- | --- | --- | --- | --- |
| *trnK* | tRNA-Lys (anticodon UUU) | 46,954–47,025 | 72 | B | | |
| *trnR* | tRNA-Arg (anticodon UCU) | 47,030–47,102 | 73 | B | | |
| *nad1* | NADH dehydrogenase subunit 1 | 47,163–48,107 | 945 | B | 314 | ATG / TAA |
| *nad6* | NADH dehydrogenase subunit 6 | 48,109–48,798 | 690 | B | 229 | ATG / TAG |
| *orf92* | homing-endonuclease-like protein (similar to the endonuclease gene en2 of other dictyostelids; Heidel and Glöckner 2008), not in an intron | 48,988–49,266 | 279 | B | 92 | ATG / TAA |
| *trnP* | tRNA-Pro (anticodon UGG) | 49,430–49,503 | 74 | B | | |
| *atp9* | ATP synthase subunit 9 | 49,675–49,941 | 267 | B | 88 | ATG / TAA |
| *trnM2* | tRNA-Met (anticodon CAU) | 50,209–50,280 | 72 | B | | |

**Table S2. Mitochondrial and nuclear differences between strains of one species and between closely related species.** Each row gives single-base substitutions per 1,000 positions compared. Coding DNA comprises the coding sequences of the nuclear gene models named in each block and the 34 mitochondrial protein-coding genes without introns. Non-coding DNA includes all other positions. The ratio divides the mitochondrial value by the nuclear value. In *D. giganteum* the mitochondrial counts incorporate the expected difference given the variant frequencies of each pair (Supplementary Methods 6). In *D. giganteum*, the ratios are 0 in the 10 pairs among the five strains that carry only MtvarI. In the 11 pairs that include 46c6 or 46d2, they range from 0.1459 to 0.3789 across all sites and from 0.2069 to 0.5029 in coding DNA. Mean rows show the mean and standard deviation over pairs. Full values are in Online Resource 2, Table 12. In pairs involving 46c6 or 46d2, the expected number of differences is a share of the 13 substitutions, determined by the variant proportions in the two strains. Mean values for the differences between genomes in terms of mtDNA, or the ratios of mt to nuclear DNA differences, are uninformative, because strain pairs fall into two distinct classes and the strains represent a small sample of what must exist in nature. Any two of the five strains with MtvarI only differ in nuclear DNA, at 0.0230 to 0.372 of every 1,000 positions, but not in mitochondrial DNA.

| Pair | Nuclear DNA | | | | Mitochondrial DNA | | | | Ratio | |
|---|---|---|---|---|---|---|---|---|---|---|
| | **positions (Mb)** | **all** | **coding** | **non-coding** | **positions (bp)** | **all** | **coding** | **non-coding** | **all** | **coding** |
| *D. giganteum*, 7 strains (PGGB graph; gene models: AUGUSTUS, 46a3) | | | | | | | | | | |
| 46a3 – 46c6 | 24.38 | 0.332 | 0.272 | 0.557 | 45,157 | 0.126 | 0.135 | 0.113 | 0.3789 | 0.4972 |
| 46a3 – 46d2 | 24.38 | 1.21 | 1.04 | 1.88 | 45,157 | 0.225 | 0.242 | 0.202 | 0.1857 | 0.2339 |
| 46a3 – F4 | 24.38 | 0.359 | 0.143 | 1.18 | 45,157 | 0 | 0 | 0 | 0 | 0 |
| 46a3 – F5 | 24.38 | 0.0382 | 0.0294 | 0.0718 | 45,157 | 0 | 0 | 0 | 0 | 0 |
| 46a3 – F15 | 24.38 | 0.0371 | 0.0252 | 0.0820 | 45,157 | 0 | 0 | 0 | 0 | 0 |
| 46a3 – F16 | 24.38 | 0.0230 | 0.0169 | 0.0463 | 45,157 | 0 | 0 | 0 | 0 | 0 |
| 46c6 – 46d2 | 24.38 | 0.930 | 0.803 | 1.41 | 45,157 | 0.154 | 0.166 | 0.139 | 0.1658 | 0.2069 |
| 46c6 – F4 | 24.38 | 0.666 | 0.392 | 1.70 | 45,157 | 0.126 | 0.135 | 0.113 | 0.1887 | 0.3448 |
| 46c6 – F5 | 24.38 | 0.343 | 0.274 | 0.602 | 45,157 | 0.126 | 0.135 | 0.113 | 0.3663 | 0.4929 |
| 46c6 – F15 | 24.38 | 0.343 | 0.273 | 0.608 | 45,157 | 0.126 | 0.135 | 0.113 | 0.3664 | 0.4959 |
| 46c6 – F16 | 24.38 | 0.334 | 0.269 | 0.580 | 45,157 | 0.126 | 0.135 | 0.113 | 0.3762 | 0.5029 |
| 46d2 – F4 | 24.38 | 1.54 | 1.16 | 3.01 | 45,157 | 0.225 | 0.242 | 0.202 | 0.1459 | 0.2095 |
| 46d2 – F5 | 24.38 | 1.22 | 1.04 | 1.92 | 45,157 | 0.225 | 0.242 | 0.202 | 0.1840 | 0.2333 |
| 46d2 – F15 | 24.38 | 1.22 | 1.04 | 1.93 | 45,157 | 0.225 | 0.242 | 0.202 | 0.1840 | 0.2335 |
| 46d2 – F16 | 24.38 | 1.22 | 1.03 | 1.90 | 45,157 | 0.225 | 0.242 | 0.202 | 0.1853 | 0.2343 |
| F4 – F5 | 24.38 | 0.369 | 0.145 | 1.21 | 45,157 | 0 | 0 | 0 | 0 | 0 |
| F4 – F15 | 24.38 | 0.372 | 0.147 | 1.22 | 45,157 | 0 | 0 | 0 | 0 | 0 |
| F4 – F16 | 24.38 | 0.363 | 0.142 | 1.20 | 45,157 | 0 | 0 | 0 | 0 | 0 |
| F5 – F15 | 24.38 | 0.0459 | 0.0262 | 0.120 | 45,157 | 0 | 0 | 0 | 0 | 0 |
| F5 – F16 | 24.38 | 0.0372 | 0.0240 | 0.0871 | 45,157 | 0 | 0 | 0 | 0 | 0 |
| F15 – F16 | 24.38 | 0.0359 | 0.0198 | 0.0969 | 45,157 | 0 | 0 | 0 | 0 | 0 |
| *D. discoideum*, 3 strains (PGGB graph; gene models: NCBI RefSeq, AX4) | | | | | | | | | | |
| AX4 – CR116C | 22.95 | 24.3 | 21.3 | 33.9 | 39,083 | 59.3 | 37.9 | 92.6 | 2.440 | 1.780 |
| AX4 – OT3A | 22.95 | 24.1 | 21.2 | 33.2 | 39,083 | 59.9 | 42.2 | 87.5 | 2.487 | 1.987 |
| CR116C – OT3A | 22.95 | 8.32 | 7.57 | 10.7 | 39,083 | 22.4 | 14.3 | 35.0 | 2.693 | 1.893 |
| **mean ± s.d. (3 pairs)** | | 18.9 ± 9.16 | 16.7 ± 7.90 | 25.9 ± 13.2 | | 47.2 ± 21.5 | 31.5 ± 15.0 | 71.7 ± 31.9 | 2.540 ± 0.1346 | 1.887 ± 0.1036 |
| *D. citrinum*, 3 strains (PGGB graph; gene models: NCBI, Cf3b) [a] | | | | | | | | | | |
| Cf3b – OH494 | 15.96 | 21.8 | 19.7 | 32.5 | 20,478 | 42.7 | 32.7 | 58.4 | 1.957 | 1.661 |
| Cf3b – GS8b | 15.96 | 21.8 | 19.7 | 32.4 | 20,478 | 42.8 | 32.7 | 58.7 | 1.965 | 1.662 |
| OH494 – GS8b | 15.96 | 0.479 | 0.387 | 0.948 | 20,478 | 1.71 | 0.798 | 3.15 | 3.567 | 2.064 |
| **mean ± s.d. (3 pairs)** | | 14.7 ± 12.3 | 13.2 ± 11.1 | 21.9 ± 18.2 | | 29.1 ± 23.7 | 22.1 ± 18.4 | 40.1 ± 32.0 | 2.496 ± 0.9272 | 1.796 ± 0.2324 |
| Pairs of species (nuclear: Progressive Cactus; mitochondrial: direct alignment) [b] | | | | | | | | | | |
| *D. giganteum* 46a3 – *D. gargantuum* | 16.18 | 92.8 | 82.9 | 130 | 37,094 | 65.5 | 59.8 | 74.2 | 0.7059 | 0.7210 |

| **Pair** | **Nuclear DNA** | | | | **Mitochondrial DNA** | | | | **Ratio** | |
|---|---|---|---|---|---|---|---|---|---|---|
| | **positions (Mb)** | **all** | **coding** | **non-coding** | **positions (bp)** | **all** | **coding** | **non-coding** | **all** | **coding** |
| *D. brefeldianum* – *D. capitatum* | 20.01 | 74.5 | 64.8 | 102 | 41,922 | 56.2 | 49.4 | 66.4 | 0.7550 | 0.7617 |
| *D. discoideum* AX4 – *D. citrinum* OH494 | 15.89 | 78.9 | 72.3 | 112 | 46,335 | 93.0 | 86.5 | 101 | 1.178 | 1.197 |
| *D. firmibasis* TNS-C-14 – *D. intermedium* | 17.92 | 94.8 | 87.3 | 120 | 43,563 | 88.3 | 81.3 | 98.6 | 0.9321 | 0.9316 |

[a] The mitochondrial comparison covers less than half of the genome (20,478 of 61,224 positions). [b] The mitochondrial values of these pairs count single-base substitutions outside runs of five or more identical bases. The divergences compared with MtvarIII in the main text use the positions shared in the protein-coding gene alignments.

**Online Resource 2.** Workbook with 12 tables. The contents sheet lists each table with its data and units. Row-level listings (FCS-GX calls, all NUMT candidates, all tRNA genes, every gene copy and its type, every protein-coding gene in every genome, every difference of MtvarIII from MtvarI, the genes of the nuclear tree, and the reference proteins used to find the protein-coding genes) are tab-separated files in the folder data_tables of the code release, described in data_tables/README.txt.

**Supplementary Note 10. Notes on Online Resource 2 tables. Online Resource 2, Table 3.** In the MtvarI strains 46a3, F4, F5, F15 and F16, the variant identifier Mutect2 (https://gatk.broadinstitute.org/hc/en-us/articles/360037593851-Mutect2) does not find the MtvarII base at any of the 15 differences. The 291 other calls that pass the filters of Mutect2, in the seven strains together, lie in or next to runs of 8 to 14 identical bases (A or T), where sequencing errors are common, and none is carried by more than 14.35% of the reads (163 of 1,136, in F4; at most 11.2% in the other six strains). We excluded these calls when assessing whether the seven strains carry any further variant.

**Online Resource 2, Table 3d.** In both strains, nearly every read pair carries either the MtvarI bases at both differences or the MtvarII bases at both; at most four read pairs for any pair of differences in either strain carry one MtvarI and one MtvarII base. These few can be explained by errors in reading: of differences 14 and 15, one is a run of A's, and the length of such a run is often misread.

**Online Resource 2, Table 4.** Sharma et al. (2026) inferred that the RNAseq data come mainly from post-aggregation stages of development (slug and early culmination). Each sequenced RNA fragment was read from both ends. Of the 27,311,360 read pairs, 20,952,245 (76.7% of all pairs) mapped to the 46a3 assembly. The 9,995,119 pairs that mapped to the mitochondrial genome accounted for 47.7% of the 20,952,245 mapped pairs. Of the mitochondrial pairs, 94.53% mapped to rRNA genes, almost all to *rnl* and *rns*. Protein-coding genes accounted for 2.82% of the mitochondrial pairs, open reading frames for 0.46% and tRNA genes for 0.03%. The remaining 2.15% of mitochondrial pairs were unassigned, for example because they mapped to more than one site or overlapped two neighbouring genes.

**Online Resource 2, Table 9.** Of the 62 NUMTs identified in dictyostelid genomes, 38 reach the end of their contig and so could instead be joins made during assembly. Eleven nuclear copies cover a whole mitochondrial protein-coding gene (in *D. cf. discoideum* M4B and S6B, *D. citrinum* Cf3b and *H. album*), and each of these genes is also present in the mitochondrial genome of the same strain.

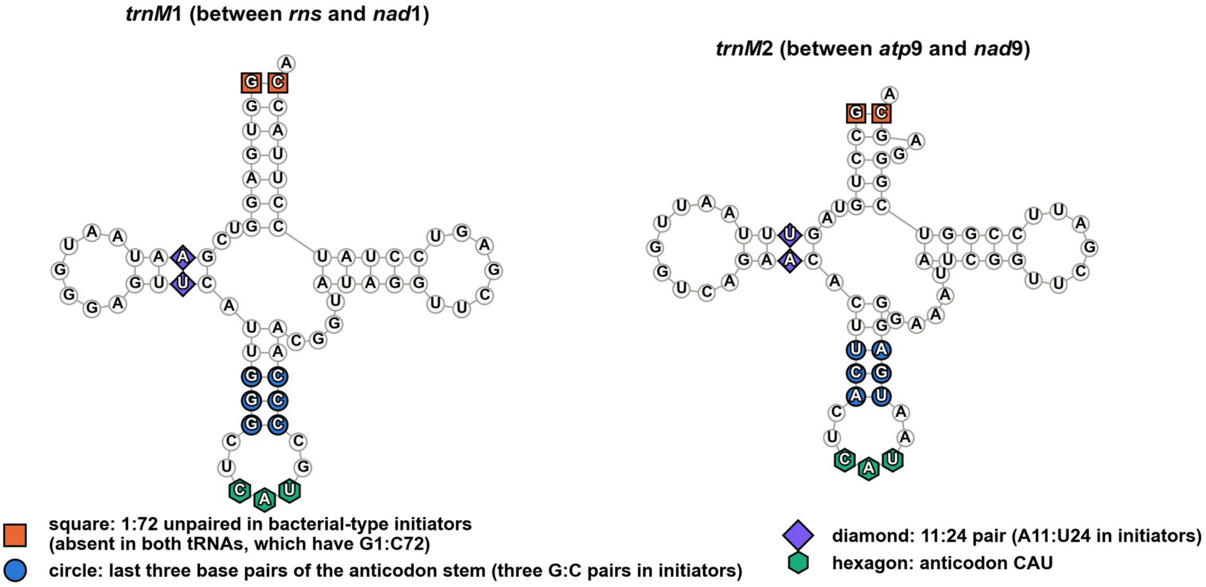



**Fig. S1** Predicted structures of the two methionine tRNAs of *D. giganteum*, whose sequences are identical across the seven strains. *trnM1* lies between *rns* and *nad1* and *trnM2* between *atp9* and *nad9*. Orange squares mark bases 1 and 72 at the top of the acceptor stem. Typical bacterial-type initiators have unpaired bases there. Both tRNAs shown here have a G1:C72 pair. Blue circles mark the last three base pairs of the anticodon stem, all G:C in *trnM1*. Purple diamonds mark the 11:24 pair of the D stem, A:U in *trnM1*. Green hexagons mark the CAU anticodon in both structures (Supplementary Note 4)

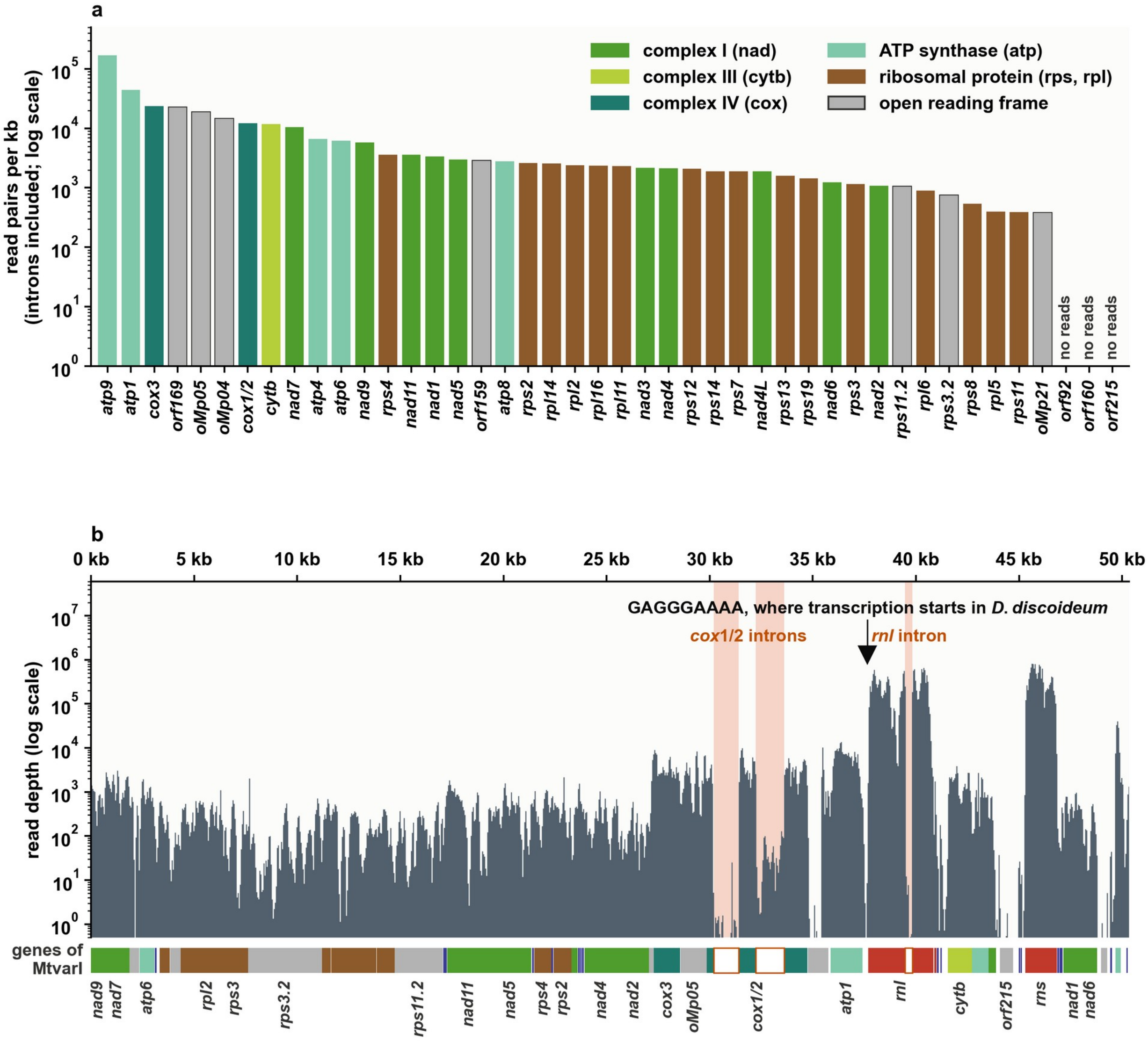


**Fig. S2** Mitochondrial RNA in the published *D. giganteum* transcriptome (SRR042784 and SRR042785). **a** Read pairs per kb of each of the 34 protein-coding genes and 10 additional open reading frames, including introns in feature lengths, on a log scale. Bars are ordered by read pairs per kb. Colours distinguish protein functions as in the key, with additional open reading frames in grey. *orf92*, *orf160* and *orf215* are labelled “no reads”. **b** Mean read depth from both runs in consecutive 50-bp windows, shown on a log scale along the MtvarI circle from *nad9*. The gene track uses the same colours as **a**, with rRNA in red and tRNA in dark blue. Peach shading and white, orange-outlined boxes mark the two *cox1/2* introns and the *rnl* intron (Online Resource 2, Table 4). The black triangle marks GAGGGAAAA at position 37,655 of MtvarI, 35 nucleotides before *rnl*. In *D. discoideum*, Barth et al. (2001) used primer extension to locate the 5′ end of the RNA that carries *rnl*. The mapped end is the first G of GAGGGAAAA, at position 18,514 of the mitochondrial genome (NC_000895.1), 66 nucleotides before *rnl*. Le et al. (2009) showed that transcription starts at that end. The whole mitochondrial genome is transcribed from this site into one long precursor RNA, which is probably cut into eight transcripts that each carry several genes (Le et al. 2009)

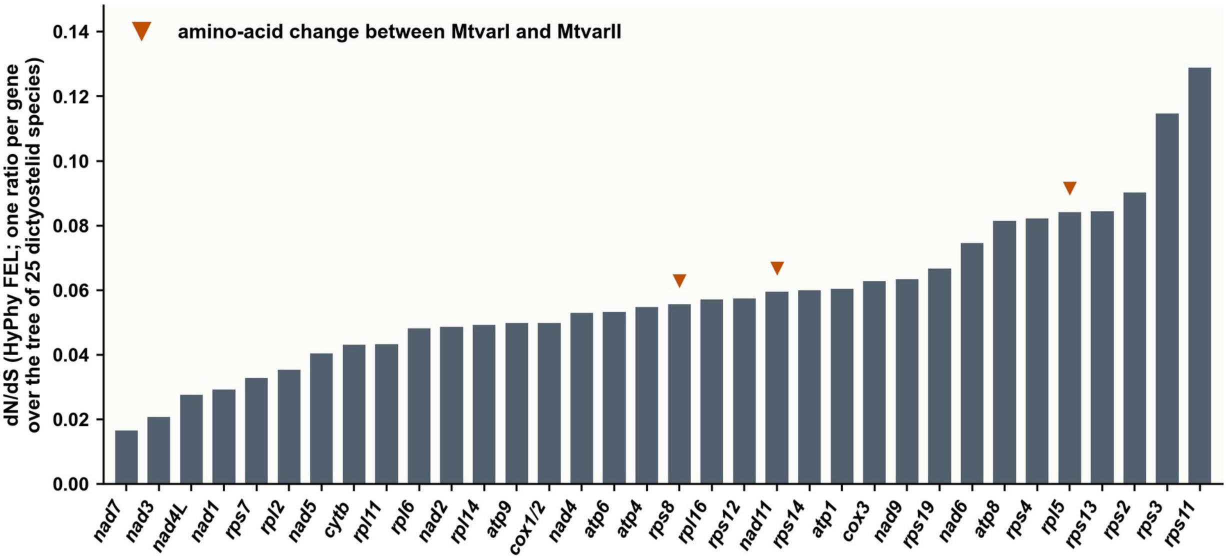


**Fig. S3** Ratios of amino-acid-changing to silent substitution rates (dN/dS) for the 34 mitochondrial protein-coding genes across 25 dictyostelid species. Each grey bar gives the HyPhy FEL estimate for one gene over the tree. Bars are ordered from 0.0166 (*nad7*) to 0.1288 (*rps11*). Orange downward triangles mark *nad11*, *rps8* and *rpl5*, which have amino-acid changes between MtvarI and MtvarII. Values are listed in Online Resource 2, Table 8 and the method is described in Supplementary Methods 8

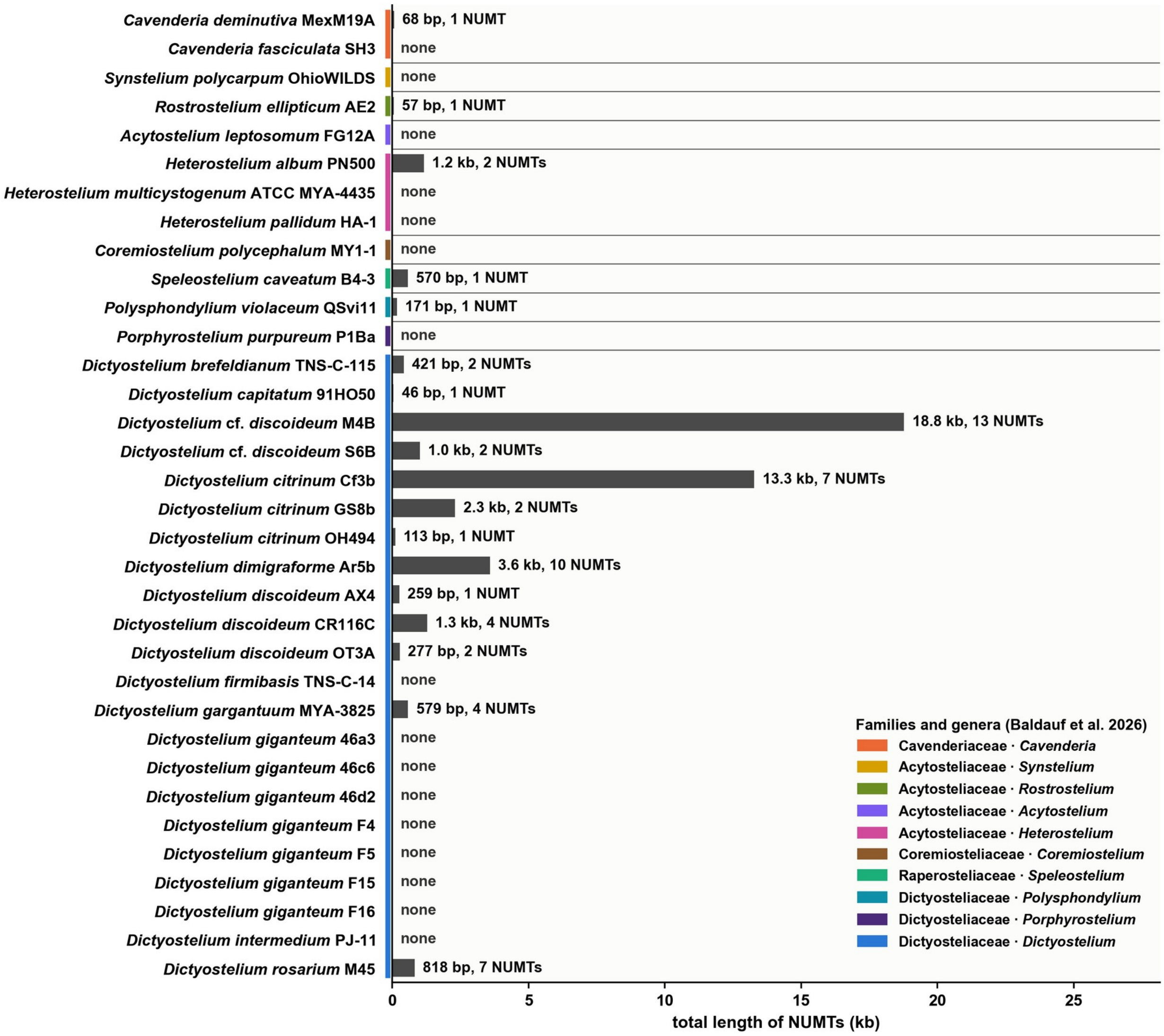


**Fig. S4** Nuclear copies of mitochondrial DNA (NUMTs) in the 34 dictyostelid genomes (23 species) screened. Grey bars show the total length of NUMTs per genome on the kb axis. Each label gives the total length and the number of NUMTs, or “none” for the 16 genomes (10 species) without an accepted NUMT. These include all seven *D. giganteum* strains and *D. firmibasis*. Bands to the left mark families and genera (Baldauf et al. 2026). See Supplementary Methods 5 and Online Resource 2, Table 9

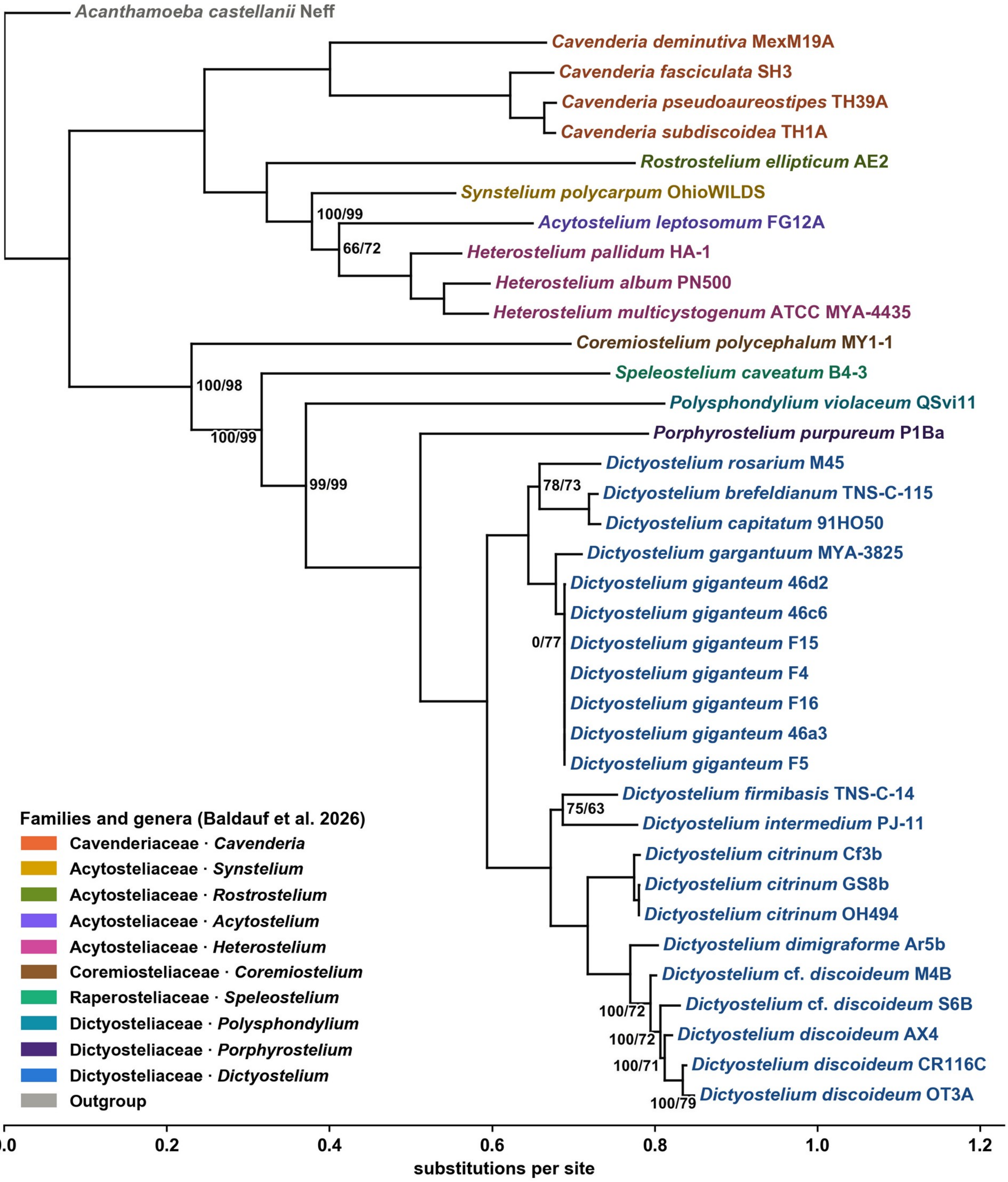



**Fig. S5** Maximum-likelihood mitochondrial phylogeny of 36 dictyostelid genomes (25 species) rooted on *A. castellanii* Neff. The tree uses 34 concatenated proteins (8,420 amino-acid positions in six partitions, Supplementary Methods 7). Tip colours follow the family and genus key (Baldauf et al. 2026), with the outgroup in grey. Printed pairs give SH-aLRT and ultrafast bootstrap support, in that order, at branches with ultrafast bootstrap support below 100%. The scale gives substitutions per site. The two root branches are shortened for display. Before shortening, the distance from *A. castellanii* to the ingroup root is 3.53 substitutions per site
